# RNA Zoo: a collection of AI models for RNA function prediction

**DOI:** 10.64898/2026.12.13.773717

**Authors:** Eric Malekos, Susan Carpenter

**Affiliations:** Department of Biomolecular Engineering, University of California Santa Cruz, Santa Cruz, CA, 95064, USA; Department of Molecular, Cell and Developmental Biology, University of California Santa Cruz, Santa Cruz, CA, 95064, USA

## Abstract

Task-specific RNA deep learning models predict translation, structure, splicing, and chemical modification of RNA from sequence, and RNA foundation models produce information-rich embeddings that can be used as features for many prediction tasks. Each model depends on its own environment, input format, weights, and license, making them hard to run, compare, or check. Here we present RNA Zoo, a Nextflow pipeline that packages 23 RNA deep learning models, 13 task-specific models and 10 foundation models, and allows running them from one interface in tailored containers on CPU or GPU. We used this framework to compare models for similar tasks and to interrogate what foundation-model embeddings encode. We found that for five of nine models, GC content and 3-mer frequencies predicted most of the variance of the embeddings. We explored the use of embeddings as inputs for predictive tasks and found that the best frozen embeddings with a linear head separated coding from noncoding transcripts better than an established coding-potential tool when length and GC content were matched. We also found that small classifier heads with embedding inputs predicted benchmark modification sites better than matched one-hot models and a dedicated supervised model. RNA Zoo makes applying, testing, and benchmarking these models straightforward, and containerization makes this work portable and easy to expand.

## Introduction

Deep learning models now predict many properties of RNA from sequence. For translation, models call initiation and termination sites [1], predict translation efficiency across cell types [2], refine ribosome profiling signals [3] or call translated open reading frames from them [4], predict mRNA half-life [5] and ribosome load from 5’ untranslated regions (UTRs) [6], and choose codons for protein expression in a given host [7]. Others predict secondary and tertiary structure [8–10], the effect of variants on splicing [11, 12] and sites of chemical modification [13]. RNA foundation models (FMs), pretrained on millions of sequences without reliance on labeled data, offer general-purpose embeddings for downstream tasks [14–24].

These models can speed up scientific testing and discovery, but each depends on its own software environment, input format, and weights. Package managers, container systems and workflow managers solve this for conventional bioinformatics tools [25–29], but deep learning models vary in their pretrained weights and inputs, increasing the complexity of execution.

The embeddings that foundation models compute, high-dimensional numerical representations of each sequence, can replace the nucleotide sequence as input to predictive models. Whether they improve on the sequence itself is unsettled: probes of frozen DNA language models in regulatory genomics found no substantial advantage over one-hot encoded sequences [30]. RNA foundation models have been benchmarked against one another [31–33] and, after fine-tuning, against task-specific models retrained on the same data [34], but what their embeddings encode, and which models suit which tasks, remain open questions.

Here we describe RNA Zoo, a Nextflow pipeline that runs 23 RNA deep learning models, 13 task-specific models and 10 foundation models, from one interface, each in its own Docker or Singularity container, on CPU or GPU, with fine-tuning heads for the foundation models (Fig. 1). The models vary in parameter count, licenses, input limits and pooling approach (Tables 1 to 3). We ran the task-specific models on named human genes and on held-out structures, variants and modification sites, and compared the models with one another. We then turned to foundation models and asked what their embeddings encode, with each comparison specified in advance. The best frozen embeddings separate coding from noncoding transcripts better than the coding-potential calculator CPC2 when length and GC content are matched [35], and on a modification benchmark, small classifier heads on the best frozen embeddings outperform matched one-hot baselines and MultiRM, a supervised model built for RNA modification prediction. The value of embeddings depends on the task, and RNA Zoo demonstrates how to build classifiers on top of embeddings and simplifies applying them to new tasks.

**Fig. 1.**
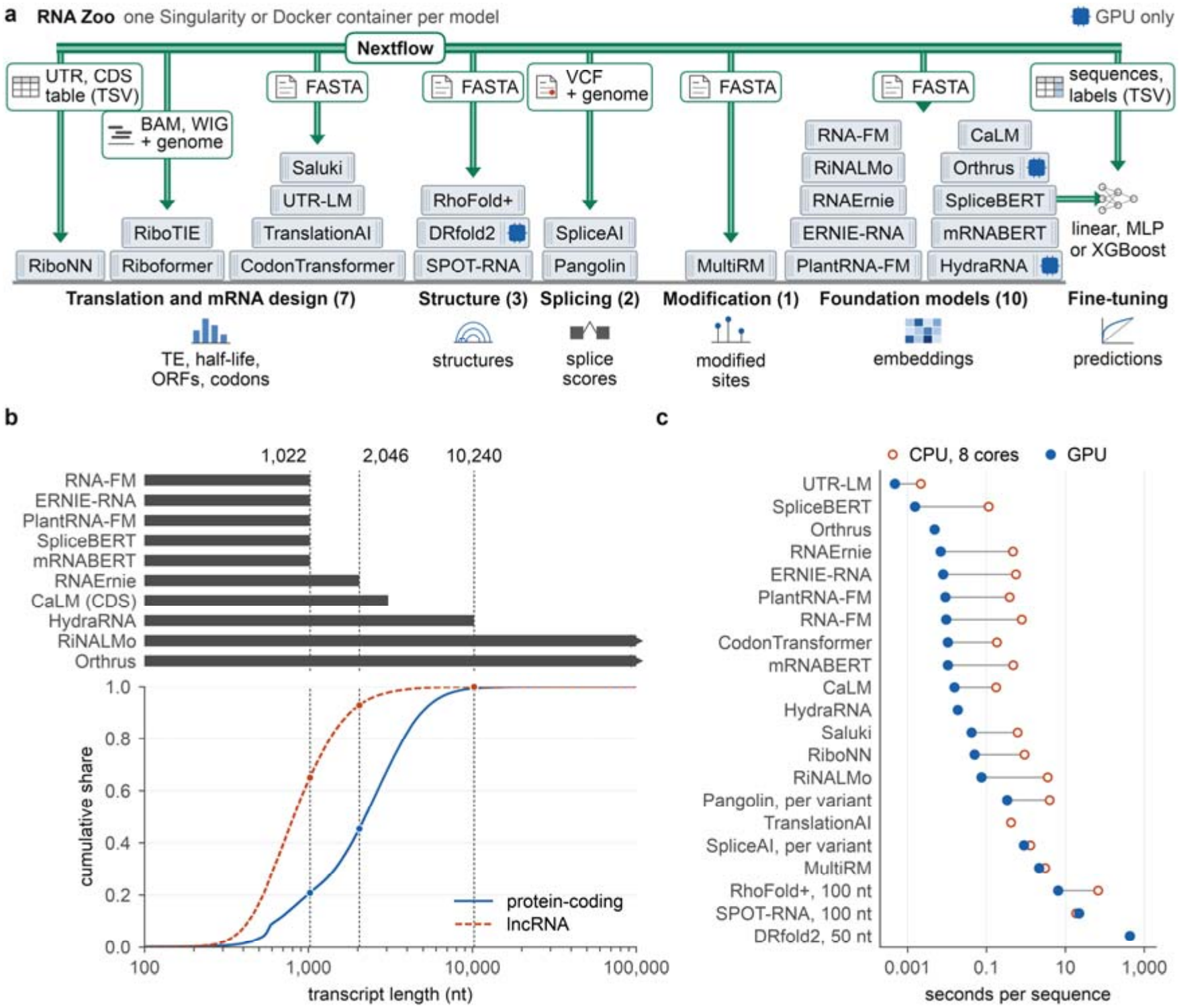
RNA Zoo runs 23 RNA deep learning models from one interface. **a**, Models, each in its own environment, are stacked by task, and Nextflow passes each stack model inputs: FASTA sequences (mRNA, 5’ UTR, CDS, protein or RNA); for RiboNN, a TSV of each transcript’s 5’ UTR, CDS and 3’ UTR; for RiboTIE, ribosome profiling alignments (BAM), and for Riboformer, their coverage (WIG); and for SpliceAI and Pangolin, variants (VCF). These last four also read the genome and annotation. CDS, coding sequence; UTR, untranslated region; TE, translation efficiency; ORF, open reading frame; TSV, tab-separated values; lncRNA, long noncoding RNA. **b**, The longest input each foundation model reads (bars, top), with the cumulative share of GENCODE v49 human protein-coding (solid) and lncRNA (dashed) transcripts by length (bottom). Vertical lines mark windows in nucleotides: 1,022 to 1,024 (RNA-FM, ERNIE-RNA, PlantRNA-FM, SpliceBERT), 2,046 (RNAErnie) and 10,240 (HydraRNA, which averages chunks of longer inputs). RiNALMo and Orthrus have no fixed limit. **c**, Marginal time per sequence on eight CPU cores and one GPU, the median of three replicates in the resource benchmark (Supplementary Table 2). Inputs are 512 nucleotides long unless labeled. TranslationAI runs only on CPU; DRfold2, HydraRNA and Orthrus only on the GPU. RiboTIE and Riboformer were not benchmarked.

## Results

### The RNA Zoo pipeline

Each model runs from its own container image with packaged weights (Fig. 1a and Supplementary Table 1).

Input sequences are limited by model-specific context windows (Fig. 1b). A 1,022-nucleotide window, the limit of RNA-FM and ERNIE-RNA, reads 21% of human GENCODE v49 protein-coding transcripts whole, and a 2,046-nucleotide window 45%; for long noncoding RNAs (lncRNAs) the shares are 65% and 93%. HydraRNA reads 10,240 nucleotides and averages over chunks of longer inputs. RiNALMo and Orthrus have no fixed limit. mRNABERT’s 1,022 tokens cover 39% of protein-coding transcripts whole, and CaLM’s 1,024 codons 92% of coding sequences.

To benchmark resource requirements, 213 combinations of model, device and input size were each run three times (Fig. 1c, Supplementary Figs. 1 and 2, Supplementary Table 2). For 14 of the 17 models that run on both devices, one GPU was substantially faster (4.5 to 82 times) per sequence than eight CPU cores. However, for SpliceAI and MultiRM the GPU was only 1.4 times faster, and for SPOT-RNA it was slower. Times per sequence ranged from 0.5 milliseconds (UTR-LM on the GPU) to 7 minutes for a 50-nucleotide DRfold2 prediction. Memory stayed below 12 GB except for ERNIE-RNA on the CPU, which grew with the number of sequences (20 GB for 1,000), and the longest inputs of RhoFold+ (400 nucleotides, 13 GB of GPU memory) and RiNALMo (8,192 nucleotides, 15 GB; Supplementary Figs. 1b and 2b,c).

### Translation models

Five of the seven translation models in RNA Zoo predict from sequence alone, and we report results from all five (Fig. 2 and Supplementary Fig. 3): TranslationAI, which calls translation start and stop sites [1]; RiboNN, which predicts translation efficiency in 78 human cell types [2]; UTR-LM, which predicts mean ribosome load from a 5’ UTR [6]; Saluki, which predicts mRNA half-life [5]; and CodonTransformer, which chooses codons for protein expression in a given host [7]. We tested TranslationAI, UTR-LM and RiboNN on start codons and the sequence around them, RiboNN, UTR-LM and Saluki against measurements that they were not trained on, and CodonTransformer against the codon usage of the hosts it designs for. RiboTIE and Riboformer read ribosome profiling data [3, 4] and are described in Table 1.

**Fig. 2.**
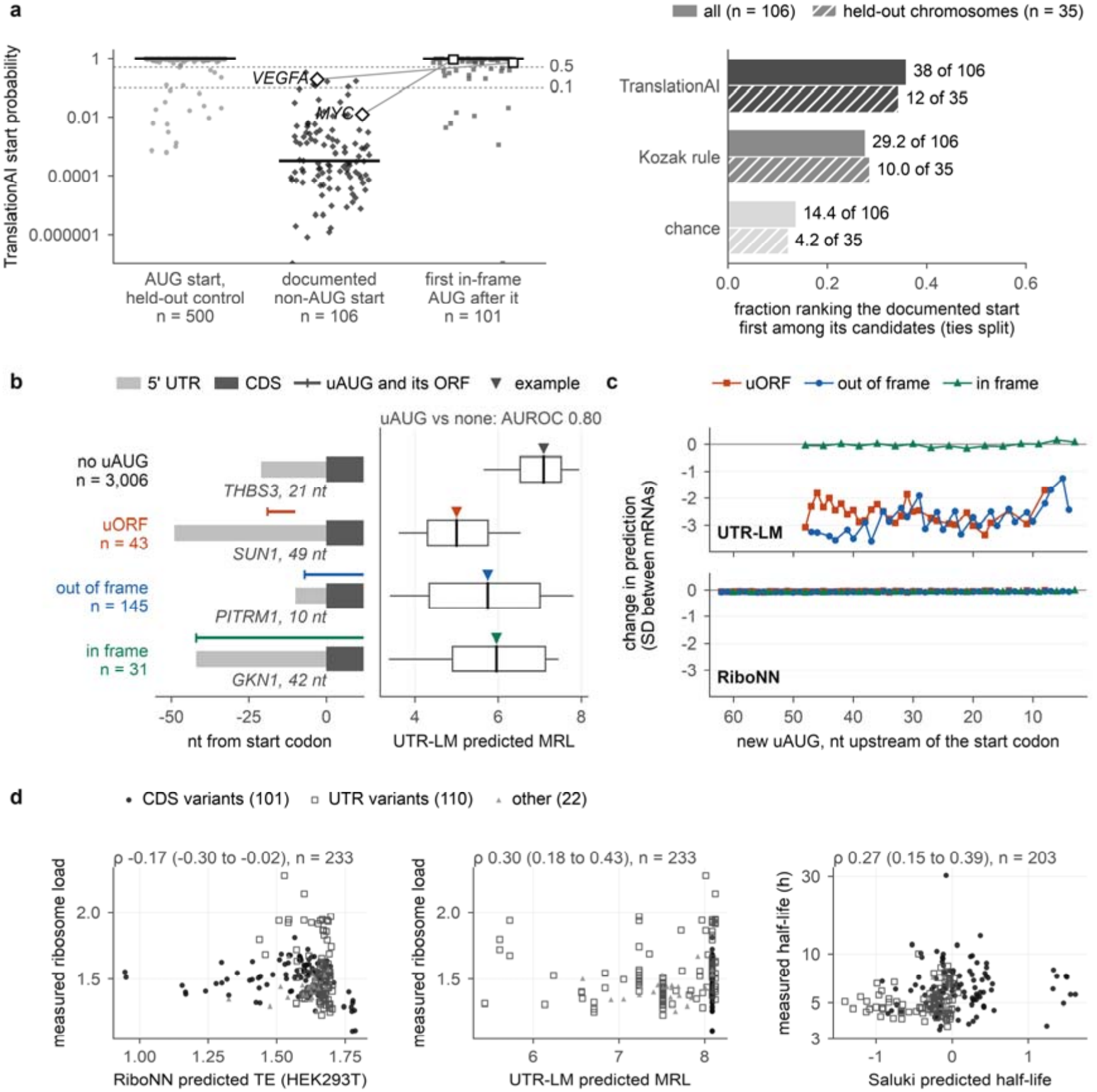
Translation models. **a**, TranslationAI start probability at the 106 non-AUG starts documented by GENCODE v49, at the first in-frame AUG after each, and at the AUGs of 500 canonical mRNAs from the model’s held-out chromosomes; bars, medians; dotted lines, the model paper’s cutoffs. Right, how often the documented start ranks first among the codons that could begin the same N-terminal extension, by TranslationAI, a Kozak rule and chance. **b**, UTR-LM mean ribosome load (MRL) for the 3,225 distinct canonical 5’ UTRs of at most 50 nt, grouped by their first upstream AUG (uAUG): none, an upstream open reading frame (uORF) ending inside the 5’ UTR, out of frame and overlapping the start, or in frame. **c**, Median change in prediction when a triplet upstream of the start codon of 50 mRNAs without a uAUG becomes AUG, in standard deviations of each model’s predictions between the mRNAs; UTR-LM reads the last 50 nt, so its scan stops 48 nt upstream. **d**, Predictions against measurements for 233 mRNAs designed for PERSIST-seq and measured in HEK293T cells (half-life for 203): RiboNN’s translation efficiency (TE) and UTR-LM’s MRL against ribosome load, and Saluki’s half-life against half-life; Spearman’s rho with 95% bootstrap intervals. AUROC, area under the receiver operating characteristic curve; CDS, coding sequence.

GENCODE v49 [36] documents 106 distinct translation start sites at codons other than AUG, each supported by publication or conservation; most are CUG (53) or GUG (18). None of these non-AUG starts reached a TranslationAI start probability of 0.5, the cutoff its authors use, but seven reached 0.1. For comparison, on 500 canonical mRNAs from its held-out chromosomes, the position TranslationAI scored highest was the annotated AUG start for 482. For 101 of the documented non-AUG starts, an in-frame AUG lies downstream; for 93 of these, TranslationAI scored that downstream AUG highest (including MYC and VEGFA, genes with annotated CUG starts [37, 38]; Fig. 2a).

We also asked whether TranslationAI ranks a documented non-AUG start above the other codons that could begin the same N-terminal extension: AUG and near-cognate codons (one base from AUG) in frame between the nearest upstream stop codon and the next AUG. TranslationAI ranked the documented start highest for 38 of the 106 starts, random choice would rank 14 highest, and a rule scoring the two key positions of the Kozak context [39] ranked 29 highest. For the 35 starts on held-out chromosomes, the counts were 12, 4 and 10. This indicates that TranslationAI has some ability to identify alternate start codons despite being trained mainly on AUG starts [1].

UTR-LM’s ribosome-load model reads only the last 50 nucleotides of a 5’ UTR, the length of the reporters it was trained on [6, 40]. We ran it on the 3,225 distinct canonical 5’ UTRs of at most 50 nucleotides. The 219 with an upstream AUG (uAUG) received lower predicted load than the rest (median 5.58 against 7.10; area under the receiver operating characteristic curve, AUROC, 0.80, 95% interval 0.76 to 0.83; one-sided Mann-Whitney p < 0.001; Fig. 2b), consistent with uAUG initiation inhibiting translation.

We then wrote new uAUGs into 50 mRNAs whose 5’ UTRs had none. Each triplet 3 to 62 nucleotides upstream of the start codon was changed to AUG and, as controls, to AGU, GAU and GUA. UTR-LM lowered its prediction for >99.6% of the uAUGs that open a reading frame overlapping the coding sequence (CDS) and for 98.8% of those that open an upstream open reading frame (uORF), by about 2.8 and 2.6 times the spread of its predictions between these mRNAs. For uAUGs in frame with the CDS, which extend the protein, its prediction changed little (median −0.01; Fig. 2c). Reporter assays show the same distinction between frames [40], and models that pool over the whole 5’ UTR lose it [41]. RiboNN, trained on endogenous transcripts rather than reporters, lowered its prediction for 99.2% of the uAUGs, by 0.06 times that spread, with similar medians for the three frames (−0.026, −0.024 and −0.026).

We compared the predictions with measurements on 233 mRNAs built from varied UTRs and CDSs, whose ribosome load (all 233) and in-cell half-life (203 of them) were measured in HEK293T cells [42]. UTR-LM’s predictions correlated with ribosome load with Spearman’s rho 0.30 (95% interval 0.18 to 0.43). RiboNN’s predictions were anticorrelated with ribosome load, with rho −0.17 (−0.30 to −0.02), and with rho −0.10 among the 59 designs that differ only in their 5’ UTR (Fig. 2d). Saluki’s predictions correlated with in-cell half-life with rho 0.27 (0.15 to 0.39), and the GC content of the CDS alone with rho 0.17.

Finally, we tested CodonTransformer. Scored against the host each was made for (human, *Escherichia coli* or yeast), every recoding had a higher codon adaptation index (CAI), a measure of how consistently a sequence uses its host’s most common codons [43], than the native sequence or random recodings (Supplementary Fig. 3a). Placed back into their native transcripts, the human recodings scored above every random recoding of the same protein for seven of the eight tested human proteins by Saluki but for none by RiboNN (Supplementary Fig. 3b). In these in silico tests, RiboNN’s predictions agreed least with the measurements and with the other models.

### Structure and splicing models

Next we tested structure and splicing predictors. These included SPOT-RNA, which predicts secondary structure, including pseudoknots [8], and RhoFold+ and DRfold2, which predict three-dimensional (3D) structure [9, 10]. SpliceAI and Pangolin score the effect of a variant on splicing [11, 12]. We started by running the structure prediction models on solved structures from the lncRNAs MALAT1 and NEAT1 and on the XIST A-repeat (Fig. 3a to c).

**Fig. 3.**
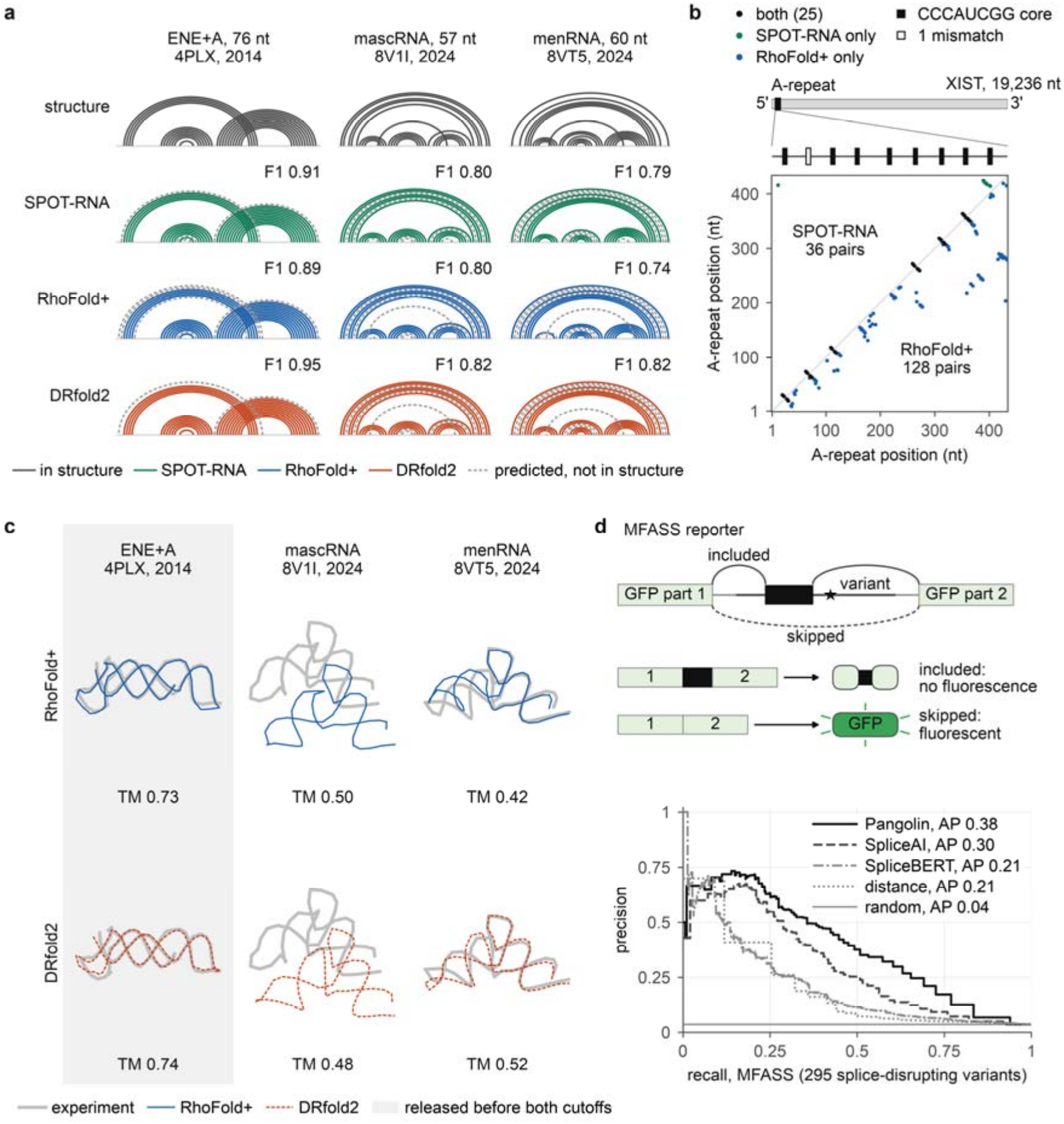
Structure and splicing models. **a**, Base pairs in three solved structures (top row; canonical and G-U pairs), those predicted by SPOT-RNA and RhoFold+, and those in DRfold2’s three-dimensional (3D) model, with F1 over base pairs. Dashed gray arcs are predicted pairs absent from the structure. ENE+A (PDB 4PLX) is an engineered minimal construct of the MALAT1 3’ end; mascRNA (8V1I) is processed from MALAT1 and menRNA (8VT5) from the 3’ end of NEAT1. **b**, The XIST A-repeat: above, its place in the canonical XIST transcript (nucleotides 313 to 745 of 19,236) and its repeat cores with eight exact copies of CCCAUCGG and a copy with one mismatch; below, its predicted base pairs as a contact map, SPOT-RNA above the diagonal, RhoFold+ below, pairs predicted by both in black. It has no solved structure. **c**, RhoFold+ and DRfold2 predictions superposed on the experimental structure (gray) by US-align in RNA mode, as C3’ traces on the reference’s first two principal axes, with TM-scores normalized by the reference length. Shaded, released before training cutoffs. **d**, Above, the MFASS splicing assay [49]. Each variant (star) lies in 170 nucleotides of human intron, exon and intron between two exons that carry the two parts of one green fluorescent protein (GFP). Skipping the human exon joins them into fluorescent GFP, and including it interrupts GFP. Below, precision-recall curves for the 8,299 variants on chromosomes 1, 3, 5, 7 and 9, which SpliceAI’s and Pangolin’s training excluded; 295 disrupt splicing. Rankings: Pangolin’s and SpliceAI’s maximum scores, a zero-shot SpliceBERT score, closeness to the nearest annotated splice site (distance), and random ranking. AP, average precision.

A model that saw a structure in training may predict it closely by “memorizing the training data”. Of the three solved structures, the engineered MALAT1 ENE+A triple helix (Protein Data Bank, PDB, entry 4PLX) was released before the training cutoffs of both 3D models [44], and MALAT1 mascRNA (8V1I) and NEAT1 menRNA (8VT5) were released after them [45, 46]. Base-pair F1 was 0.91 on ENE+A and 0.80 and 0.79 on the later structures for SPOT-RNA, 0.89, 0.80 and 0.74 for RhoFold+’s secondary structure, and 0.95, 0.82 and 0.82 for the pairs in DRfold2’s 3D models, called by the same rule as for the solved structures (Fig. 3a). All three predicted more pairs than the structures contain (recall 0.80 to 1.00, precision 0.70 to 0.91). Pairs read from RhoFold+’s own 3D models scored lower than its secondary-structure output (0.89, 0.72 and 0.61), so reading pairs from a 3D model does not by itself favor DRfold2. On the 433-nucleotide XIST A-repeat, which has no solved structure, SPOT-RNA predicted 36 pairs and RhoFold+ 128, with 25 in common (Fig. 3b). On 23 structures released in 2025 and 2026, SPOT-RNA had a higher mean F1 than the thermodynamic model RNAfold [47] (0.68 against 0.58). On 5,401 structures from RNA families absent from its training data, the two scored similarly (0.60 against 0.62, as reported for that set [48]); the difference came from the non-canonical pairs SPOT-RNA predicts, which count as errors against these reference structures, and disappeared when only canonical pairs were scored (Supplementary Fig. 4a,b and Supplementary Table 3).

In 3D, RhoFold+ and DRfold2 reached template modeling scores (TM-scores, a measure of 3D structure similarity) of 0.73 and 0.74 on ENE+A and 0.42 to 0.52 on the two later structures (Fig. 3c). This drop is consistent with exposure to the earlier structure in training. On 24 structures released in 2025 and 2026, mean TM-scores were 0.27 for RhoFold+ and 0.38 for DRfold2, which scored higher on 20 of the 24 (Supplementary Fig. 4c and Supplementary Table 4).

Next we tested splicing predictions versus measurements from a massively parallel splicing assay [49]. Of the 8,299 assayed variants on chromosomes that both SpliceAI and Pangolin held out from training, 295 disrupt splicing. Average precision was 0.38 for Pangolin, 0.30 for SpliceAI and 0.21 for a zero-shot score from SpliceBERT, a self-supervised masked language model [23], the same as ranking variants by their distance to the nearest annotated splice site (0.21); a random ranking gives 0.04 (Fig. 3d and Supplementary Tables 5 and 6). In an earlier benchmark on massively parallel splicing assays of five genes, SpliceAI and Pangolin also performed best of eight predictors [50]. On ClinVar variants [51] in two genes on the held-out chromosomes, MLH1 and ABCA4, both Pangolin and SpliceAI separated the 393 pathogenic or likely pathogenic variants at canonical splice sites from 2,963 benign or likely benign variants (AUROC 1.000). For the 96 pathogenic intronic variants away from those sites, AUROC was 0.956 for SpliceAI and 0.977 for Pangolin (average precision 0.78 and 0.83; random ranking, 0.03), and the tools flagged 54 and 56 of them at the 0.5 cutoff (Supplementary Fig. 4e,f; ZEB2, a gene on a training chromosome, in Supplementary Fig. 4d).

### What foundation-model embeddings encode

After packaging and testing the task-specific models, we began working with the ten foundation models in RNA Zoo. These deep learning models range from 10 million to 651 million parameters, read nucleotides, codons, a mixture of the two or one-hot tracks, and use Transformer, state-space (Mamba) or hybrid architectures (Table 2). Each returns one vector per sequence, the average over its tokens (Fig. 4a). We embedded two panels of identical sequences with every model: 5,000 human and mouse protein-coding and lncRNA transcripts cut to their first 1,000 nucleotides (all models but CaLM, which reads codons), and 2,500 human and mouse coding sequences cut to their first 999 nucleotides (chosen to be divisible by three).

**Fig. 4.**
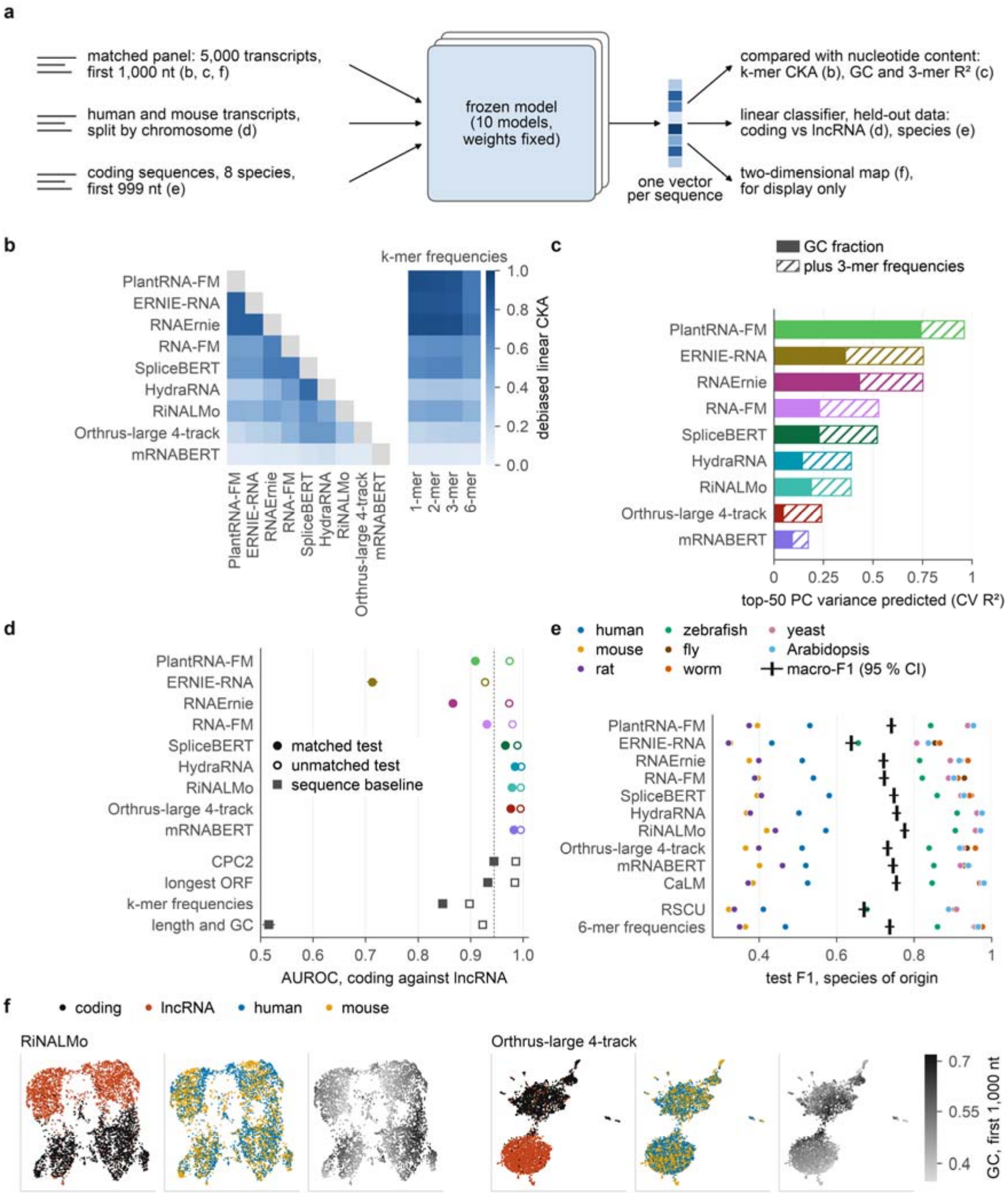
What frozen RNA foundation-model embeddings encode. **a**, The set-up: each of the ten foundation models (Table 2) turns each input sequence into one vector (the mean over tokens), which the panels analyze. **b**, Debiased linear centered kernel alignment (CKA) between the embeddings of each pair of models (left) and between each model’s embeddings and overlapping k-mer frequencies of the input (right), on the matched panel: 5,000 human and mouse protein-coding and lncRNA transcripts cut to their first 1,000 nucleotides, the same input for every model. **c**, Share of the variance in each model’s top 50 principal components predicted under fivefold cross-validation from GC fraction and from GC fraction plus the 64 3-mer frequencies, on the matched panel. **d**, Coding against lncRNA transcripts: area under the receiver operating characteristic curve (AUROC) of a logistic-regression head on each frozen embedding, trained on even-numbered autosomes of human and mouse and tested on chromosomes 1, 3, 5, 7 and 9, with test transcripts matched on length and GC content (4,132 per class; 95% bootstrap intervals, 2,000 resamples) or unmatched. Dotted line, CPC2, the baseline best on validation. **e**, Species of origin from the first 999 nucleotides of coding sequences of eight species, split by OrthoDB orthogroup so that no gene family spans training and test: test F1 for each species and macro-F1, their mean, with its 95% bootstrap interval. RSCU, relative synonymous codon usage. **f**, RiNALMo and Orthrus-large 4-track embeddings of the matched panel in two dimensions (UMAP of the first 50 principal components), colored by biotype, species and GC content of the first 1,000 nucleotides.

We first measured how much each embedding reflects the nucleotide content of its input. If an embedding mainly encodes nucleotide content, transcripts with similar GC content lie close together in embedding space whatever their function. We compared each embedding with the nucleotide frequencies of its input by debiased linear centered kernel alignment (CKA), which scores how similarly two representations arrange the same sequences. The embeddings of RNAErnie, PlantRNA-FM and ERNIE-RNA closely followed nucleotide frequencies (CKA 0.88 to 0.92), whereas those of Orthrus-large 4-track and mRNABERT were nearly independent of them (0.26 and 0.12; Fig. 4b). Likewise, GC content and 3-mer frequencies predicted 75% to 96% of the variance of the first three embeddings, but 17% to 39% for HydraRNA, RiNALMo, Orthrus-large 4-track and mRNABERT (Fig. 4c). Coding sequences gave a similar ranking, except that HydraRNA ranked last (Supplementary Fig. 5b), and mRNABERT’s low CKA reflects a single coordinate that dominates its variance (Supplementary Fig. 5c,d).

We then asked whether embeddings separate protein-coding from lncRNA transcripts beyond nucleotide content. Coding and lncRNA transcripts differ in length and GC content: a classifier on these two features reached an AUROC of 0.92 on held-out chromosomes, and 0.52 when test transcripts were matched on both (Fig. 4d). On the matched test set, linear heads on HydraRNA, mRNABERT, RiNALMo, Orthrus-large 4-track and SpliceBERT embeddings reached AUROCs of 0.966 to 0.985, 0.02 to 0.04 above CPC2, the sequence baseline best on validation (0.945), with paired bootstrap intervals excluding zero. mRNABERT’s wrapper reads the longest open reading frame (ORF) as codons, so part of its result likely comes from that ORF call: the longest ORF alone reached 0.933. Matching lowered the AUROC most for the four embeddings that most closely follow nucleotide frequencies: ERNIE-RNA, RNAErnie, PlantRNA-FM and RNA-FM all fell below CPC2.

We next asked whether embeddings identify the species of a coding sequence, which codon usage and nucleotide content already partly do. With coding sequences from eight species split by orthogroup, so that no gene family spans training and test sets, logistic regression on 6-mer frequencies reached a macro-F1 of 0.737. RiNALMo reached 0.776, the only embedding whose advantage over this baseline held after correcting for testing ten models (Benjamini-Hochberg adjustment); HydraRNA and CaLM, which reads codons, reached 0.755 and 0.754, above the baseline before this correction but not after (Fig. 4e). The other seven embeddings scored at or below the baseline. Every embedding distinguished fly, worm, yeast and Arabidopsis (F1 0.81 to 0.98) and confused human, mouse and rat (0.32 to 0.58; Fig. 4e and Supplementary Fig. 6a). No embedding or baseline separated the coding sequences of two *Arabidopsis thaliana* genomes annotated by different pipelines (AUROC 0.47 to 0.53; Supplementary Fig. 6b). Two-dimensional maps of these coding sequences separate distant lineages for some models, most clearly CaLM, but none separates human, mouse and rat (Supplementary Fig. 7). Maps of the transcript panel likewise separate coding from lncRNA transcripts but mix human and mouse transcripts (Fig. 4f and Supplementary Fig. 8). For ERNIE-RNA, these and all other analyses use the mean of its token outputs, because its classification token mostly records the input’s first nucleotide (Supplementary Table 7); averaging tokens also outperformed other pooling for DNA foundation models [52].

### Ortholog retrieval

To further develop intuition about FM embeddings, we next asked whether orthologous transcripts lie near each other in embedding space. Each human protein-coding gene was used as a query against all 20,110 mouse protein-coding genes, ranked by cosine similarity of their embeddings, with Ensembl Compara strict one-to-one orthologs as the correct answers [53] (Fig. 5a). Each gene was represented by its Ensembl canonical transcript from GENCODE (v49 for human, vM38 for mouse). Settings were chosen on human genes from odd-numbered autosomes (tuning genes, 8,424 queries) and results reported once on human genes from even-numbered autosomes (test genes, 6,733 queries). With raw embeddings, the fraction of queries whose ortholog ranked first (recall at rank 1, R@1) was highest for Orthrus, which was pretrained to minimize the distance between transcripts of orthologous genes from more than 400 mammals [22], so this test closely resembles its training. Orthrus-large 4-track reached R@1 0.890 on raw embeddings, HydraRNA 0.694 and RiNALMo and mRNABERT 0.397. Cosine similarity of 6-mer counts reached 0.328, and nearest neighbors on length and GC content 0.003.

**Fig. 5.**
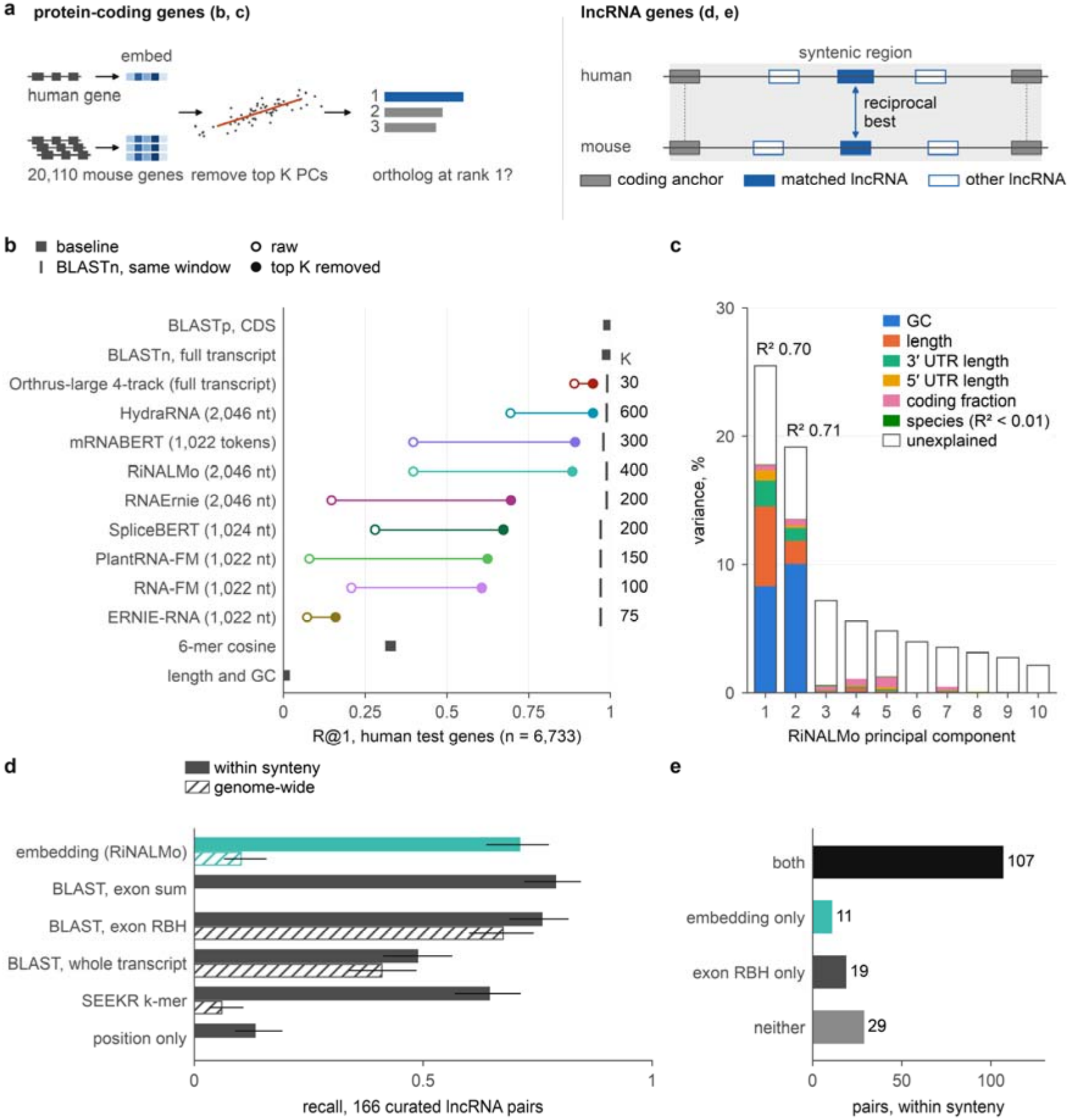
Ortholog retrieval from embeddings and from alignment. **a**, The two set-ups. Protein-coding (b, c): each human gene queries all 20,110 mouse protein-coding genes by cosine similarity of embeddings, raw or after removing the top K principal components (PCs), and is a hit when its Ensembl Compara one-to-one ortholog ranks first. lncRNA (d, e): the candidates are the mouse lncRNAs in the syntenic region or genome-wide, and the predicted ortholog is the reciprocal best match by exon embeddings or exon BLAST. **b**, Recall at rank 1 (R@1) on the 6,733 test genes, with Wilson 95% intervals, raw and after removing the top K PCs, K chosen on the 8,424 tuning genes and listed at right. Baselines: BLASTp of the coding sequences, BLASTn of full transcripts, cosine similarity of 6-mer counts and nearest neighbor on length and GC content. **c**, Share of the variance held by each of RiNALMo’s top ten PCs, split among the features in the key by the Shapley split of their joint in-sample R²; coding fraction is coding sequence over transcript length. **d**, Recall of 166 curated human and mouse lncRNA ortholog pairs within synteny and genome-wide, with Wilson 95% intervals, for the RiNALMo exon embedding pipeline, exon BLAST scored by summed bitscore or by reciprocal best hits (RBH), whole-transcript BLAST, SEEKR k-mer profiles [56] and the candidate nearest the flanking anchor genes (position only). **e**, Pairs recovered within synteny by the embedding pipeline and by exon RBH.

We were surprised that orthologous genes were not nearest neighbors more frequently, especially given that mouse and human gene embeddings were well mixed in earlier experiments. To address this, we borrowed a technique from natural language processing: removing the top K principal components (PCs) from the embeddings [54]. We iteratively dropped the first K PCs and checked R@1 to find the optimal K. With K chosen on the tuning genes, R@1 on the test genes was 0.946 for HydraRNA (K = 600), 0.892 for mRNABERT (K = 300), whose pretraining also aligns mRNA with protein embeddings [20], 0.883 for RiNALMo (K = 400), 0.695 for RNAErnie, 0.672 for SpliceBERT, 0.624 for PlantRNA-FM, 0.607 for RNA-FM and 0.159 for ERNIE-RNA (Fig. 5b and Supplementary Fig. 9a). The removed PCs carry 96.7% to 99.98% of the variance of each of these eight models (Supplementary Fig. 9d). We explored the sequence features contributing to the PCs in RiNALMo. The first two PCs, which hold 45% of its variance, are each about 70% explained by transcript length, GC content, coding fraction and UTR lengths, mostly by GC content and length, whereas species explains less than 1% of any of the first ten PCs (Fig. 5c). PCs fitted on rat transcripts gave R@1 of 0.838 for RiNALMo and 0.881 for mRNABERT (Supplementary Fig. 9b), so they reflect the embedding space rather than a fit to the evaluation species.

On the same queries, BLASTp of the coding sequences reached R@1 0.994, BLASTn of whole transcripts 0.990, and BLASTn restricted to the windows the models read 0.970 to 0.989 [55]. Each embedding at its selected K scored below BLASTn on the same window (exact McNemar test, Benjamini-Hochberg q at most 5.9e-64); 22 queries were found only by HydraRNA and 311 only by BLASTn, and 21 only by mRNABERT and 606 only by BLASTn (Supplementary Fig. 9c).

Unlike protein-coding genes, long noncoding RNAs evolve quickly, and many have no detectable ortholog. We tested 166 curated human and mouse lncRNA ortholog pairs (Methods). For each human lncRNA, the candidate orthologs were the mouse lncRNAs in the syntenic region, between the mouse orthologs of the protein-coding genes that flank the human gene (Fig. 5a). For this analysis we used RiNALMo, one of the two best fully self-supervised masked language models at protein-coding ortholog retrieval (Fig. 5b). Because lncRNAs lack coding sequences, we used exons as units, expecting some exons to be better conserved than whole transcripts. We embedded every exon with RiNALMo, paired each exon of the human gene with its most similar exon among all candidates when the match was mutual, and scored each candidate by the summed similarity of the pairs it received; a pair counted as recovered when the human and mouse genes were each other’s top candidates. The BLAST approaches used the same reciprocal rule with different scores: summed exon bitscore adds the BLAST scores of all exon matches between two genes, exon-level reciprocal best hits (RBH) add only those of exon pairs that are each other’s best match, and whole-transcript BLAST aligns each gene’s longest transcript. We also used SEEKR-style profiles, which compare lncRNAs by their k-mer frequencies [56]. Within syntenic regions, the embedding pipeline recovered 118 pairs, summed exon bitscore 131 and exon RBH 126 (Fig. 5d). The embedding pipeline found 6 pairs that summed-exon BLAST missed, and BLAST found 19 that the pipeline missed (exact McNemar p = 0.015); against exon RBH the counts were 11 and 19 (p = 0.20; Fig. 5e). Choosing the candidate closest to the flanking protein-coding genes identified only 22 of the 166 pairs, but the embedding pipeline depended on synteny: a genome-wide search recovered only 17 pairs, against 112 for exon RBH.

### RNA modification sites

Finally, we tested whether embeddings improve the prediction of RNA modification sites over sequence alone. We used the MultiRM benchmark: 12 kinds of RNA modification, each a binary call on the base at the center of a 1,001-nucleotide window, with published training, validation and test splits [13]. We read the embeddings of seven frozen foundation models at the center token and trained linear, multilayer perceptron (MLP) and gradient-boosted tree heads on 71,721 training rows. For comparison, we trained two baselines on one-hot encoded sequence, a logistic regression on the central 41 nucleotides and a two-layer convolutional network (CNN) whose window was chosen on validation (201 nucleotides), with the same training rows, loss, optimizer, early stopping and five seeds, and ran MultiRM with its published weights (Methods; Fig. 6a). We scored each modification’s positives against every unmodified test row with the same center base (the preregistered, pooled evaluator) and, as MultiRM’s authors did, against the negatives stored with those positives (MultiRM’s evaluator). Reading the embedding at the center token scored higher than mean, max or attention pooling for five of the seven models under the pooled evaluator (Fig. 6b) and for three under MultiRM’s evaluator.

**Fig. 6.**
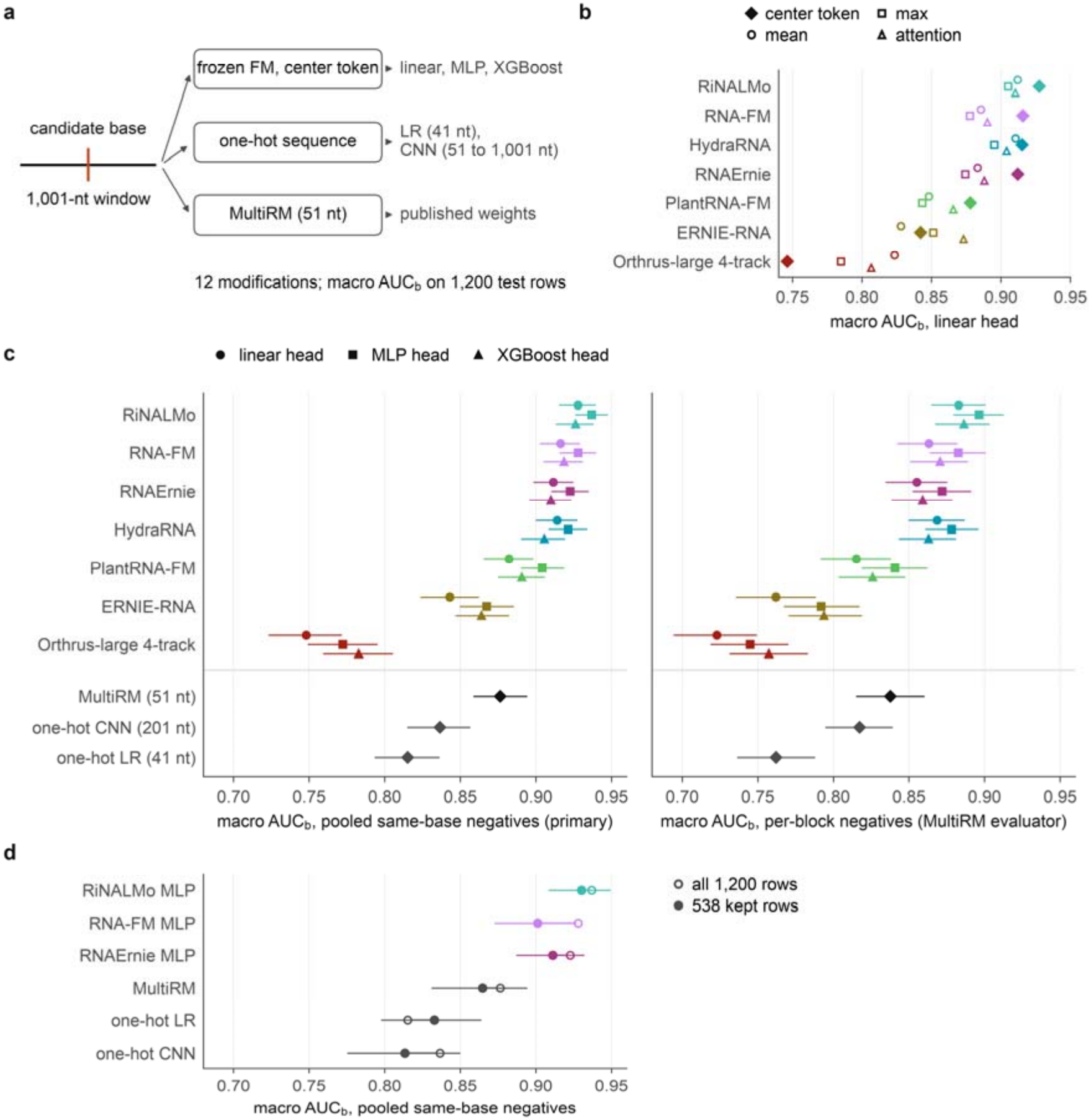
RNA modification sites. **a**, Protocol on the MultiRM benchmark. Frozen foundation-model (FM) embeddings are read at the center token of each 1,001-nucleotide window and given a linear, multilayer perceptron (MLP) or gradient-boosted tree (XGBoost) head; one-hot baselines are a logistic regression (LR) and a convolutional network (CNN). All trained arms share the training rows and five seeds. **b**, Macro area under the curve over the 12 modifications (AUC_b_, pooled as in c, left) for the center token or mean, max or attention pooling over the central 51 tokens, linear head, one seed. **c**, Macro AUC_b_ on the 1,200 test rows, mean of five seeds with 95% bootstrap intervals, against every unmodified test row with the same center base (left) or against the negatives stored with the positives, as in MultiRM’s evaluator (right). **d**, Macro AUC_b_ (pooled) on all test rows and on the 538 rows left after removing test rows whose central 101 nucleotides align to a training window over at least 80 nucleotides at 80% identity or more.

Under the pooled evaluator, the best embedding head, RiNALMo with an MLP, reached a macro area under the curve (AUC) of 0.937 (95% interval 0.926 to 0.948), the one-hot CNN 0.837 (0.815 to 0.857), the one-hot logistic regression 0.815 and MultiRM 0.876 (Fig. 6c). Under MultiRM’s evaluator the order was the same (RiNALMo MLP 0.896, MultiRM 0.838, one-hot CNN 0.817), and 8 of the 21 embedding-by-head combinations scored below MultiRM. Under every head, RiNALMo and RNA-FM scored highest, followed by RNAErnie and HydraRNA, and Orthrus-large 4-track, trained to minimize ortholog distance, lowest (0.75 to 0.78, pooled evaluator).

Across modifications, the largest difference between RiNALMo with an MLP and the one-hot CNN was for N6-methyladenosine (m6A; Supplementary Table 8). Much of it reflects the CNN’s global pooling, which discards the site’s position [41]: a CNN that reads the site’s position, tried after these results were seen, reduced the m6A difference to 0.04 and scored 0.08 below the best embedding head overall (Supplementary Fig. 10). In the BEACON benchmark, which reuses MultiRM’s data with 101-nucleotide windows, a recurrent network trained from scratch reached an AUC of 0.948, against 0.950 for fine-tuned RNA-FM [31].

Two properties of the benchmark affect these numbers. First, 662 of the 1,200 test rows (55%) align to a training window over at least 80 nucleotides at 80% identity or more, and 529 are identical to one over the central 101 nucleotides. On the 538 rows that remain, the order was unchanged: RiNALMo MLP 0.930, MultiRM 0.865, one-hot logistic regression 0.833 and one-hot CNN 0.813 (Fig. 6d). Second, every A-to-I row is padded with N from about 100 nucleotides downstream of the site, so a model that reads far enough downstream can recognize A-to-I rows under the pooled evaluator. MultiRM’s evaluator is not affected by this padding, and under it RiNALMo with an MLP scored 0.19 above the one-hot CNN on A-to-I.

## Discussion

We developed RNA Zoo to package and run 23 RNA deep learning models through one interface. We evaluated task-specific models on unseen datasets. TranslationAI, trained on annotated AUG starts, called none of the 106 documented non-AUG starts at its authors’ cutoff, but ranked them above chance among the codons that could begin the same extension. UTR-LM, trained on 50-nucleotide reporters, reproduced on endogenous 5’ UTRs and on written-in AUGs the frame-dependent effect those reporters measure. RiboNN, trained on endogenous transcripts, changed little for the same mutations, and its predictions for designed mRNAs correlated negatively with measured ribosome load. RhoFold+ and DRfold2 both scored higher on a structure released before their training cutoffs than on later ones.

The success of self-supervised masked language modeling in natural language applications has fomented a rush to build similar models for RNA applications. These models generate embeddings that can be used as inputs for downstream machine learning tasks. However, it can be challenging for new entrants to understand what the embeddings represent and how they might be applied. To facilitate the use of these powerful models, we explored their embedding spaces and tested them as inputs to several machine learning models. For five of nine models, GC content and 3-mer frequencies predicted most of the embedding variance. The four embeddings that most closely followed nucleotide frequencies scored below CPC2 at separating coding from noncoding transcripts once length and GC content were matched, and the four models least tied to nucleotide frequencies scored above it. Of the embeddings not pretrained on orthologs, only HydraRNA found most protein-coding orthologs before its top principal components were removed; the others did so only after removal or not at all. Overall, BLAST alignment found more orthologs for both protein-coding and lncRNA genes. On the MultiRM benchmark, small classifier heads on the best frozen embeddings outperformed one-hot baselines given the same rows, loss and model selection, and MultiRM, a supervised model trained on four times as many rows. In earlier probes, frozen DNA language models gave no substantial advantage over one-hot encoded sequences in regulatory genomics [30], nor did the best frozen RNA embeddings for the secondary structures of crystallized RNAs [32].

Choices inside the wrapper also affected results: the readout changed modification performance by up to 0.08 in macro AUC for a single model. ERNIE-RNA’s classification token, which its own extraction script returns, mostly records the input’s first nucleotide (Supplementary Fig. 8). Averaging its tokens instead raised every ERNIE-RNA score, but ERNIE-RNA still scored lowest on the coding, species and ortholog tests (Supplementary Table 7), so pooling explains part, but not all, of the difference. Importantly, many of the FMs cannot read full-length transcripts: RNA-FM, ERNIE-RNA, PlantRNA-FM and SpliceBERT read at most 1,022 to 1,024 nucleotides, a window that holds 21% of human protein-coding transcripts whole, so an embedding of a long transcript often describes only its first kilobase.

Other work has packaged and benchmarked sequence models [29, 31–34]; RNA Zoo runs released RNA models, task-specific and foundation, in one workflow on CPU or GPU, and reports their costs (Fig. 1c) and terms of use (Table 3). The analyses also measured how much nucleotide content explains embedding variance, matched length and GC content in the coding test, compared genome-wide ortholog retrieval with BLAST and checked the modification benchmark’s test windows against training windows.

## Methods

### RNA Zoo

RNA Zoo is a Nextflow [27] pipeline that follows the nf-core conventions [28]: one module per model, one workflow that runs every model whose input is given, and profiles that select Docker or Singularity [57] and CPU or GPU execution. Each model runs in its own container image with its weights added at build time. Models that need a GPU are skipped with a warning under the CPU profile. Nine foundation models have a fine-tuning module that trains a linear or multilayer perceptron head on frozen embeddings, and a head-only module trains these heads, or gradient-boosted trees, on embeddings computed earlier. Supplementary Note 1 describes how the 23 models were chosen, and Supplementary Note 2 their licenses.

### Resource benchmark

Each benchmark cell (one model, device and input size) ran three times. CPU runs had eight cores of an AMD EPYC 7662 node and the release’s own thread limits, which hold every process to its cores through the settings of OpenMP, MKL, OpenBLAS, NumExpr, TensorFlow, Rayon and Numba. GPU runs had one NVIDIA RTX A5500. The processor or GPU model was read inside every run and checked. Inputs were real sequences: GENCODE v49 transcripts drawn by length, proteins translated from GENCODE coding sequences for CodonTransformer, and ClinVar single-nucleotide variants on GRCh38 for SpliceAI and Pangolin. The grid crossed the number of sequences (1, 10, 100 and 1,000 at 512 nucleotides) with sequence length (128, 512, 2,048 and 8,192 nucleotides at 100 sequences), skipped lengths above a model’s input limit, and ran structure predictors at 100 nucleotides (DRfold2 at 50). Marginal time per sequence is the slope of wall time on the number of sequences (Supplementary Note 3). RiboTIE and Riboformer, which need ribosome profiling alignments, were not benchmarked.

### Documented non-AUG translation starts

Supplementary Note 4 lists what each test set below shares with the models’ training data. GENCODE v49 [36] tags a transcript non_ATG_start when its coding sequence begins at a codon other than ATG and that start is supported by publication or conservation. The 182 tagged transcripts carry 106 distinct starts, identified by gene, strand and the genomic position of the start codon’s first base. One transcript represents each, the Ensembl canonical one where tagged and otherwise the one with the longest 5’ UTR. As a control, 500 Ensembl canonical protein-coding transcripts with a complete ATG-initiated coding sequence were drawn at random from TranslationAI’s held-out chromosomes 1, 3, 5, 7 and 9. All were scored in one run through RNA Zoo (CPU image) with the initiation threshold set to the top 25,000 positions, which reports every position, and the termination threshold to the top position, which is not used. The candidate codons that could begin the same N-terminal extension as a documented start are the ATG and near-cognate codons (one substitution from ATG) in the coding frame between the nearest upstream in-frame stop codon, or the transcript start, and the first downstream in-frame ATG, or the coding stop codon where no ATG follows; the documented start is always included. A method ranks a start first when no candidate scores higher. The Kozak rule scores each candidate by how many of two positions match the optimal context, a purine at −3 and a G at +4 [39].

### Designed mRNAs with measured translation and stability

The 233 designed mRNAs of PERSIST-seq [42] were taken from the attribute table deposited with GSE173083, which gives each transcribed sequence, its coding sequence, its mean ribosome load from polysome profiling in HEK293T cells (233 designs) and its in-cell half-life (203). RiboNN and Saluki were each run once through RNA Zoo (CPU images), Saluki without exon lengths, since these mRNAs are transcribed in vitro and have no exon junctions. UTR-LM scored each design’s 5’ leader, everything before the coding sequence, of which it reads the last 50 nucleotides. Associations are Spearman correlations with 95% percentile intervals from 2,000 bootstrap resamples of designs. The table’s codon adaptation index and coding-sequence GC content were used as reference predictors on the same designs.

### Upstream AUGs written into 5’ UTRs

Fifty Ensembl canonical protein-coding transcripts were drawn at random from those whose 5’ UTR is 100 to 1,381 nucleotides long and contains no ATG, whose coding sequence begins with ATG and ends in a stop codon, and whose length is within RiboNN’s input limits. For each position 3 to 62 nucleotides upstream of the start codon, the triplet beginning there was replaced by ATG and, as controls, by AGT, GAT and GTA. A control that would itself create an ATG across the triplet boundary was left out. The change attributed to a new upstream AUG is the ATG mutant’s prediction minus the mean of its controls’. Each new upstream AUG was typed as an upstream ORF (uORF), out of frame or in frame. RiboNN scored whole mutant transcripts. UTR-LM scored the mutant 5’ UTR’s last 50 nucleotides, at positions 3 to 48.

### Codon usage of CodonTransformer recodings

CodonTransformer recoded eight human proteins (ATF4, MYC, TP53, VEGFA, TNF, CD4, SPI1 and ZEB2) for each host. The native coding sequence, the CodonTransformer recoding and two baselines were scored against the codon usage of each host with the codon adaptation index [43]. The host’s whole annotated coding set was used as the reference (the codon similarity index CodonTransformer’s authors report). We downloaded human Ensembl canonical coding sequences from GENCODE v49, and *Escherichia coli* K-12 MG1655 and *Saccharomyces cerevisiae* S288C coding sequences from NCBI RefSeq [58]. Reference sequences had to be a whole number of ACGT codons with no internal stop. Pseudogenes were removed. Methionine and tryptophan (one codon each), stop codons and the first codon (CUG in two native sequences) were excluded. The baselines drew each codon uniformly among its synonyms, or from the host’s synonymous codon frequencies, 100 times per protein.

### Structure targets and scoring

Structure targets were the sequences of solved structures, located by searching the RCSB Protein Data Bank [59]: the engineered MALAT1 ENE+A core (PDB 4PLX [44]), released before both structure predictors’ training cutoffs, and MALAT1 mascRNA (8V1I [45]) and NEAT1 menRNA (8VT5 [46]), both released after them. The XIST A-repeat (433 nucleotides spanning its eight repeat cores) was predicted in two dimensions only, having no solved structure. Base pairs were called from the deposited coordinates as mutual nearest purine N1 and pyrimidine N3 atoms within 3.5 Å, at least three positions apart in sequence, restricted to Watson-Crick and G-U pairs, and F1 over base pairs was computed for SPOT-RNA [8] and RhoFold+’s secondary-structure output [9]. Since DRfold2 [10] writes no secondary structure, we applied the same rule to its 3D models. As checks, the rule was applied to RhoFold+’s 3D models, and the DRfold2 models were annotated independently with barnaba [60]. Three-dimensional predictions from RhoFold+ and DRfold2 were compared with the reference chain by US-align in RNA mode [61], with TM-scores normalized by the reference length.

The held-out structure set used RNA-only PDB entries released between 1 January 2025 and 30 September 2026 at a resolution of 4 Å or better, with single-chain targets of 30 to 400 nucleotides. Chains resembling any RNA chain released before 2025 at 80% identity or more (RCSB sequence search) were removed, and the remainder was made non-redundant at 80% identity with CD-HIT [62], leaving one representative per cluster. Reference base pairs for these 24 targets were annotated with barnaba [60] (canonical and G-U pairs within one chain). One target whose canonical pairs all join two chains was excluded from the secondary-structure comparison. SPOT-RNA and RNAfold 2.7.2 [47] were scored by mean per-sequence base-pair F1 on these targets and on bpRNA-new, 5,401 structures from Rfam families absent from SPOT-RNA’s training data [48], with paired bootstrap intervals over sequences. RhoFold+ and DRfold2 predicted all 24 targets in three dimensions and were compared by TM-score from US-align in RNA mode, normalized by the number of residues modeled in the reference chain, with a paired bootstrap over targets.

### Splicing variants

Single-nucleotide variants in MLH1 and ABCA4, on chromosomes 3 and 1, which SpliceAI and Pangolin held out from training, were taken from the ClinVar [51] GRCh38 release within each gene’s GENCODE v49 span and 5,000 nucleotides on either side: pathogenic or likely pathogenic variants with a splice donor or acceptor consequence (393) or with only intronic, splice-region or noncoding-transcript consequences (96), and 2,963 benign or likely benign controls. SpliceAI [11] was scored by the maximum of its four delta scores for the variant’s gene and Pangolin [12] by its largest absolute change for that gene. For comparison, ZEB2, on chromosome 2, which both tools trained on, was built and scored by the same rules (18 canonical and 4 intronic pathogenic variants, 585 controls).

Splice-disrupting variants were taken from the multiplexed functional assay of splicing using Sort-seq (MFASS) [49] (KosuriLab/MFASS), which measured the inclusion of natural exons, each with 30 to 81 nucleotides of both flanking introns, in a minigene reporter. A variant was splice-disrupting when its exon inclusion index fell by 0.5 or more from a wild type of at least 0.5. SpliceAI and Pangolin were run through RNA Zoo with a 500-nucleotide window and each tool’s default masking, and a variant’s score was the maximum over the GENCODE v49 genes on the exon’s strand that overlap it. SpliceBERT was scored without training, following its authors’ code. The baseline ranked variants by their distance to the nearest annotated GENCODE v49 splice site. The models read the genomic sequence around each variant, whereas the assay placed only 170 genomic nucleotides in the reporter. The primary set was the variants on chromosomes 1, 3, 5, 7, and 9, which the training of both SpliceAI and Pangolin excluded [11, 12]; all chromosomes are reported as a secondary set. Arms were compared by average precision.

### Foundation model embeddings

Embeddings were generated for one transcript per gene, with at least two exons and 200 nucleotides, for protein-coding and lncRNA genes of human, mouse, rat, zebrafish, fly, worm and Arabidopsis. For human and mouse we chose the Ensembl canonical transcript of GENCODE v49 and vM38. For other species we chose the isoform with the longest CDS (protein-coding genes) or the longest transcript (lncRNAs); for rat, the RefSeq Select transcript where one existed, and for Arabidopsis, the .1 gene model. RiNALMo, RNAErnie and HydraRNA were given the first 2,046 nucleotides of each transcript, RNA-FM, ERNIE-RNA and PlantRNA-FM the first 1,022, mRNABERT and SpliceBERT the full transcript truncated by their wrappers (1,022 tokens, one per untranslated nucleotide and one per codon of the longest open reading frame, and 1,024 nucleotides), and Orthrus the full transcript.

Two panels were created. The matched panel holds 1,250 transcripts in each of human coding, human lncRNA, mouse coding and mouse lncRNA, sampled from transcripts of at least 1,000 nucleotides and cut to their first 1,000. The coding set holds 2,000 coding sequences from each of human, mouse, rat, zebrafish, fly, worm, yeast and two *Arabidopsis thaliana* accessions (Col-0 and C24), the first 999 nucleotides of a coding sequence of at least 999 nucleotides with an ATG start, a terminal stop and no internal stop; its first 1,250 human and 1,250 mouse sequences form the coding panel. For human and mouse these came from GENCODE, the others the longest NCBI coding sequence per gene.

### Representation similarity and nucleotide content

Similarity between two representations of the same sequences was measured with debiased linear centered kernel alignment, using the unbiased estimator of the Hilbert-Schmidt independence criterion [63, 64]. Nucleotide content was represented by overlapping k-mer frequency vectors (k = 1, 2, 3 and 6) and, on the coding panel, in-frame codon frequencies. To measure how much of an embedding reflects nucleotide content, its top 50 principal components were regressed on GC fraction and the 64 overlapping 3-mer frequencies by ridge regression, with the penalty chosen for each component by leave-one-out cross-validation over 0.001 to 1,000 and predictions made by fivefold cross-validation. The share explained is the variance-weighted mean cross-validated R-squared over the 50 components. Two-dimensional maps of every model’s matched-panel embeddings (Fig. 4f, Supplementary Fig. 8) used uniform manifold approximation and projection (UMAP) [65] (cosine distance, 30 neighbors, minimum distance 0.3) on the first 50 principal components of the standardized embeddings.

### Biotype and species probes

The coding-versus-lncRNA probe used human and mouse transcripts present for every model, split by chromosome within each species: training on even-numbered autosomes, test on chromosomes 1, 3, 5, 7 and 9, and validation on the other odd-numbered autosomes. Sex and mitochondrial chromosomes were excluded. For the matched test set, test transcripts were binned by deciles of log length and of GC content, and the larger class was subsampled to the size of the smaller in each bin. Each embedding was standardized and given an L2 logistic regression head, with the inverse penalty chosen from 0.001 to 10 on validation AUROC. Baselines read the whole transcript: logistic regression on log length and GC content, on k-mer frequencies with k from 1 to 6 chosen on validation, and on the length and coding fraction of the longest open reading frame, and the coding probability of CPC2 [35]. Each model was compared with the baseline that was best on validation (CPC2) by a paired bootstrap over test transcripts.

The species probe used the coding set’s embeddings. Each sequence was assigned to an OrthoDB v12 eukaryote-level orthogroup [66] through its gene, protein and cross-reference identifiers (Col-0 through its C24 ortholog, OrthoDB’s Arabidopsis accession), sequences without an orthogroup formed their own group, and groups were assigned to training, validation and test sets in proportions of 70, 10 and 20%, so no gene family spans two sets. The main probe has eight classes, with Arabidopsis represented by Col-0. Two different Arabidopsis annotations, Col-0 and C24, were compared to serve as a negative control. Heads were L2 logistic regressions as above with the penalty chosen on validation macro-F1. Baselines were logistic regressions on relative synonymous codon usage of the 59 codons with synonyms and on k-mer frequencies.

### Modification heads and baselines

The MultiRM benchmark [13] holds 304,661 training, 3,599 validation and 1,200 test windows of 1,001 nucleotides, each labeled for 12 modifications of the center base. Classifiers were trained on the 71,721 training rows drawn at random from the published training split: every site of nine modifications, 5,000 m1A, 8,000 m6A and 8,000 A-to-I sites (of 16,146, 64,978 and 52,418), and 31,806 unmodified rows with the same center bases. Validation and test used the published 3,599 and 1,200 rows. For each modification, positives were contrasted with unmodified rows whose center base is the same nucleotide. Embedding arms read each model’s per-token embedding at the center position from the 1,001-nucleotide window and trained a linear head, an MLP head (one hidden layer of 64 units, dropout 0.2) or gradient-boosted trees [67]. One-hot arms were a logistic regression on the central 41 nucleotides and a convolutional network (two layers of 128 filters of width 11, global max pooling) with its window chosen on validation from 51, 201 and 1,001 nucleotides. Neural arms shared the loss (class-weighted binary cross-entropy), optimizer (Adam, learning rate 0.001, weight decay 0.0001), batch size, early stopping on validation loss with a patience of ten epochs and five seeds. MultiRM was run with its published weights and a corrected prediction script in its RNA Zoo image on the central 51 nucleotides, and it reproduced its published result, a macro AUC of 0.838 under its own evaluator against 0.836 in the original report [13]. The primary metric, macro AUC_b_, is the mean over modifications of the AUROC of each modification’s test positives against every unmodified test row with the same center base. Test rows whose central 101 nucleotides aligned to any training window over at least 80 nucleotides at 80% identity or more (BLASTn, word size 7, plus strand, no low-complexity masking) were removed for the filtered analysis. Supplementary Note 5 compares one head per modification with one head for all twelve.

### Protein-coding ortholog retrieval

Each human protein-coding gene (one transcript per gene, as described) was used as a query against all mouse protein-coding genes, ranked by cosine similarity of the embeddings. The truth set was Ensembl Compara [53] strict one-to-one orthologs. A query’s rank is one plus the number of mouse genes scoring strictly higher than its ortholog; reciprocal best hits were computed over the full query set.

Post-processing removed the top K principal components (PCs) of the joint human and mouse embedding matrix after centering and then normalized each embedding to unit length, with K = 0 reported as the raw normalized embedding. K was chosen to maximize recall at rank 1 (R@1) on the tuning genes (8,424 queries from odd autosomes), with K running from 0 to one less than the embedding width, and R@1 was reported once on the test genes (6,733 queries from even autosomes). As a robustness check the PCs were fitted on rat protein-coding embeddings instead. The removed PCs were described by regressing each one’s scores on species, log length, GC content, coding fraction and log UTR lengths.

Baselines were scored on the same queries: BLASTn (dc-megablast) on full transcripts, on the first 1,022, 1,024 and 2,046 nucleotides of both sides and on the nucleotides of mRNABERT’s first 1,022 tokens, BLASTp of the translated coding sequences [55], cosine similarity of 6-mer counts, and nearest neighbor on standardized log length and GC content. A target gene’s BLAST score was its best high-scoring segment pair (HSP) bitscore. Each model was compared with the BLASTn arm on the window it had read.

### Long noncoding RNA ortholog recovery

The curated set holds 173 one-to-one human and mouse lncRNA pairs whose gene names imply orthology (for example, human ZEB2-AS1 and mouse Zeb2os) or that MGI [68], the Alliance of Genome Resources [69] or NCBI Gene [70] record as orthologs, extended by a name-stem scan of synteny candidates. Of these, 166 were testable: both genes had exon embeddings and each lay in the other’s syntenic candidate set. These sets were built in both directions from GENCODE v49 (human) and vM38 (mouse) gene coordinates [36] as follows: the three nearest protein-coding genes on each side of a lncRNA gene were mapped through Ensembl Compara orthologs [53] to the chromosome carrying the largest number of their orthologs, and the candidates were the lncRNA genes whose midpoints lay between orthologs of upstream and downstream anchors, padded by 200 kb on each side, or within 1 Mb of the orthologs when only one side mapped there.

The sequences were the exons of all lncRNA transcripts of these genes, once per gene (359,300 human and 287,671 mouse exons). Exons over 10,000 nucleotides were embedded in pieces averaged by length. Each exon’s RiNALMo [15] vector was, per dimension, the mean of its ten largest token values (“top-10” pooling). The joint human and mouse exon matrix was centered, its top 150 principal components were removed and vectors were scaled to unit length. Within a candidate set, an anchor exon was paired with its best cosine match among the exons of all candidates when that match was mutual, and a candidate’s score was the summed cosine of its pairs. A pair was recovered when the human and the mouse gene were each other’s top candidate (reciprocal best hits).

BLASTn [55] (E-value threshold 10, at most 20 target sequences per query) searched the same exons in both directions. A candidate scored the summed bitscore of all its exon pairs with a hit, or of those that were each other’s best hit between the two genes, under the same reciprocal rule. Whole-transcript BLASTn used each gene’s longest transcript (word size 11, E-value 10^-3^), and SEEKR-style profiles [56] (5-mer frequencies z-scored over both species) were compared by cosine, within synteny by summing mutual best transcript matches per candidate and genome-wide between gene means. The position-only baseline chose, reciprocally, the candidate closest to the median coordinate of the anchors’ orthologs. Genome-wide arms took every lncRNA gene of the other species as a candidate, matching exons within each candidate gene. Exact McNemar tests, not adjusted for multiplicity, compared the embedding pipeline with each exon BLAST arm on per-pair outcomes from a rerun of the exon searches (BLAST+ 2.17.0) that reproduced the original counts. Settings were chosen on this set as it grew from 144 to 173 pairs, partly after outputs were seen; no independent benchmark was scored.

### Statistical analyses

We report uncertainty as 95% intervals: Wilson intervals for fractions and, for other scores, bootstrap intervals, made by resampling the test items (queries, sequences, variants or designs) with replacement 2,000 times and recomputing the score each time. Two methods scored on the same items were compared on the same resamples, so that items hard for both do not blur the comparison. Right-or-wrong outcomes of two methods on the same queries were compared with the exact McNemar test, which uses only the queries that one method got right and the other wrong. We also used a one-sided Mann-Whitney U test (predicted ribosome load of 5’ UTRs with and without an upstream AUG), Spearman correlation (predictions against measurements of designed mRNAs) and a permutation test against a random ranking (splicing variants). The effects of upstream AUGs written into transcripts are reported without a test, because the mutants of one transcript are not independent. When several models were compared at once, p values were adjusted for the number of comparisons by the Benjamini-Hochberg procedure [71]. Every setting tuned on data, such as the number of principal components removed or the one-hot network’s window, was chosen on tuning or validation data, never on test data, by rules written down before the results existed; changes to those rules are logged with dates and reasons in the preregistration deposited with the code, and Supplementary Note 6 reports each machine-learning analysis against a checklist. Sample sizes are given with each result and in the figure legends, and random seeds are fixed in the code.

## Data availability

All inputs are public. Transcripts and annotations are GENCODE release 49 (human) and M38 (mouse), and the genome is GENCODE’s GRCh38 primary assembly [36]; orthologs come from Ensembl Compara [53] and OrthoDB v12 [66]; coding sequences of rat, zebrafish, fly, worm, yeast, *Escherichia coli* and two *Arabidopsis thaliana* accessions are NCBI RefSeq and GenBank assemblies [58, 70] whose accessions and checksums are listed with the analysis code; the other species’ transcripts in the embedding corpus come from RefSeq, GenBank, FlyBase and TAIR releases [ERIC: confirm and deposit the list: rat RefSeq GCF_015227675.2, zebrafish RefSeq GCF_000002035.6, worm WBcel235, FlyBase r6.67, TAIR12]; variants are from ClinVar (release of 19 October 2026) [51] and the MFASS assay (KosuriLab/MFASS repository, commit 9a8e4f2) [49]; structures are from the Protein Data Bank [59] and the bpRNA-new set of the mxfold2 release v0.1.1 [48]; the designed mRNAs and their measurements are GEO accession GSE173083 [42]; the modification benchmark is the published MultiRM data set [13]; and the 173 curated lncRNA pairs, assembled from GENCODE gene names, MGI [68], the Alliance of Genome Resources [69] and NCBI Gene [70], are deposited with the analysis code. The values behind every figure panel are in the figure folders of the analysis repository, each recording its source and generating script.

## Code availability

RNA Zoo is available at https://github.com/ericmalekos/RNA-Zoo, and its container images at https://github.com/ericmalekos/RNA-Zoo/packages. The analysis code, model registry and figure scripts are deposited with the data. The RNA Zoo pipeline code is released under the MIT License; each model keeps its own terms for its code, weights and container image (Table 3).

## Acknowledgments

S.C. is supported by R35GM137801 from NIGMS, and E.M. is supported by F31AI179201 from NIAID. Thanks to Drs. Karen McGinnis, Andrew Nelson, Keriyan Smith and Tian Hong for their feedback on the project.

## Author contributions

S.C. and E.M. conceptualized and administered the project. E.M. curated and analyzed data, developed software, and managed digital resources. E.M. drafted the manuscript. S.C. supervised the project, and reviewed and edited the manuscript.

## Tables

Tables 1 to 3 and the Supplementary Tables are in manuscript_tables.xlsx, one sheet each.

## Supplementary Figures

**Supplementary Fig. 1.**
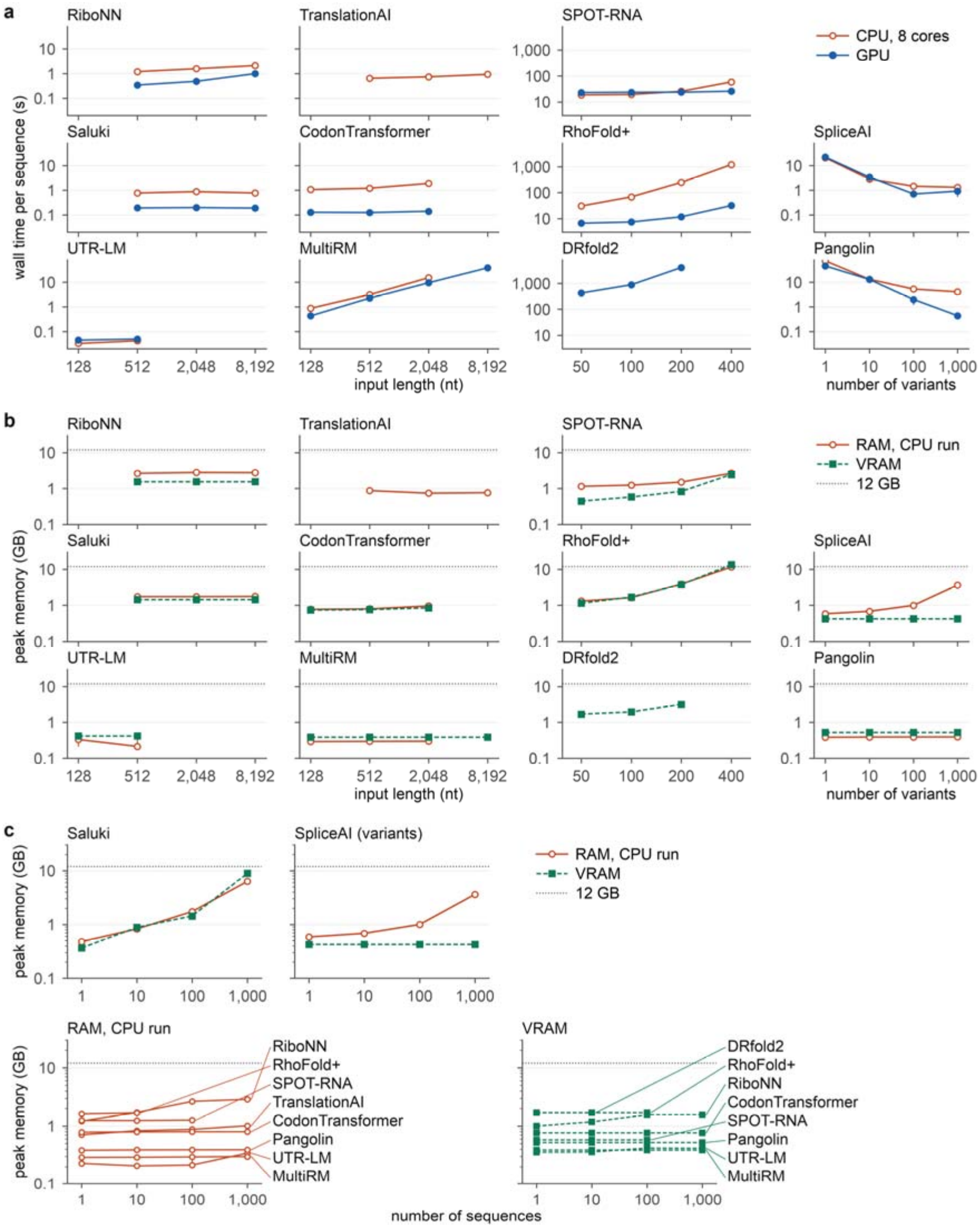
Wall time and peak memory of task-specific models. **a**, Wall time per sequence, start-up included, against input length on eight CPU cores or one GPU, for runs of 100 sequences (structure predictors 10, or one for RhoFold+ on the CPU and DRfold2); medians and ranges of three replicates. Series stop at each model’s input limit or time cap; Saluki, RiboNN and TranslationAI skip 128 nucleotides, as few complete coding sequences are that short. SpliceAI and Pangolin are plotted against the number of variants. TranslationAI runs on the CPU under both profiles and DRfold2 only on the GPU; RiboTIE and Riboformer, which need ribosome profiling data, were not run. **b**, Peak memory of the same runs: RAM of the CPU runs and the rise in GPU memory (VRAM) of the GPU runs. **c**, Peak memory against the number of sequences: above, Saluki and SpliceAI, whose memory grows with it; below, the other models.

**Supplementary Fig. 2.**
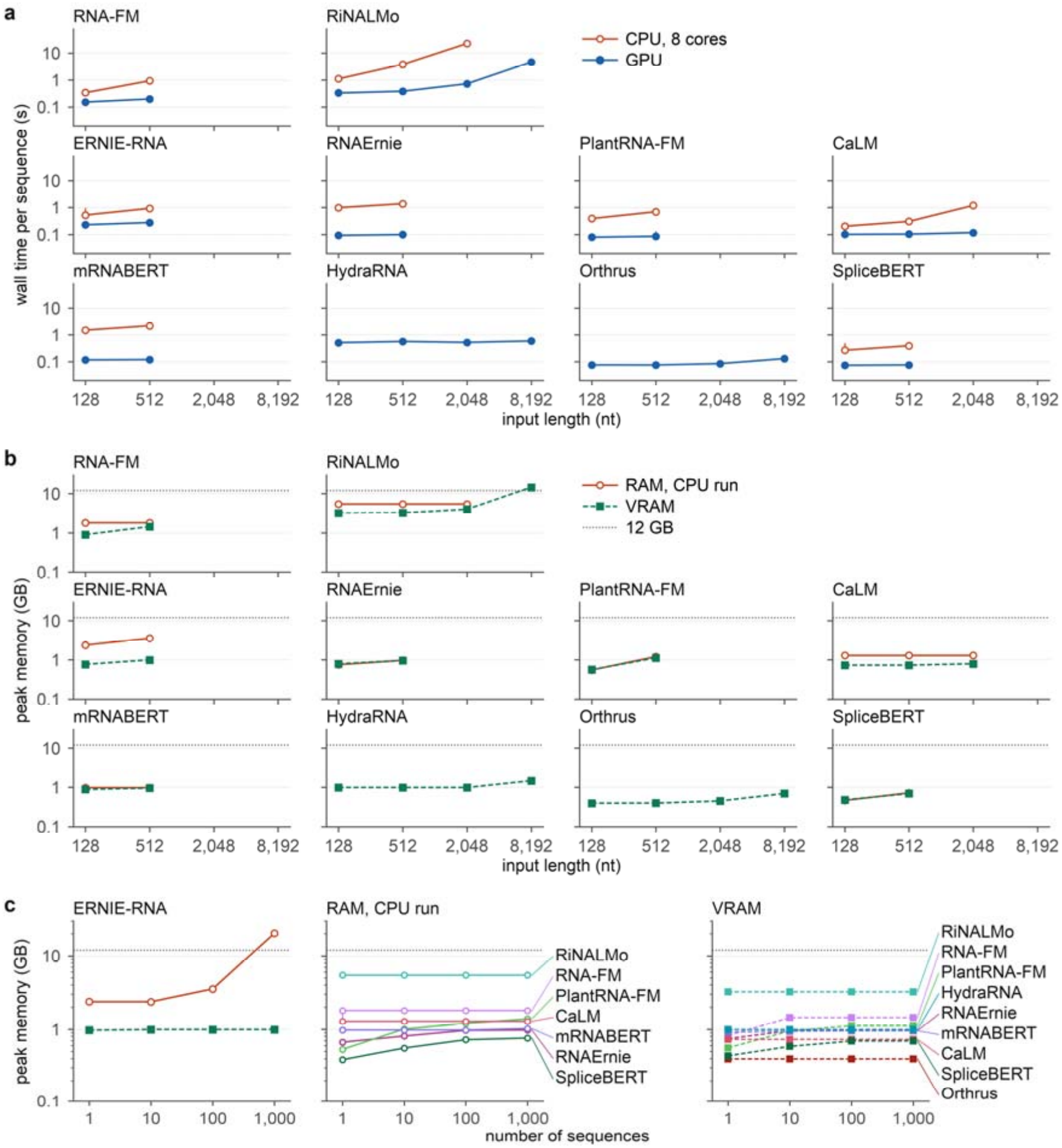
Wall time and peak memory of foundation models. **a**, Wall time per sequence, start-up included, against input length for the ten foundation models, as in Supplementary Fig. 1a; HydraRNA and Orthrus-large 4-track run only on the GPU. **b**, Peak memory of the same runs, as in Supplementary Fig. 1b. **c**, Peak memory against the number of sequences: above, ERNIE-RNA, whose CPU memory grows with it; below, the other nine models.

**Supplementary Fig. 3.**
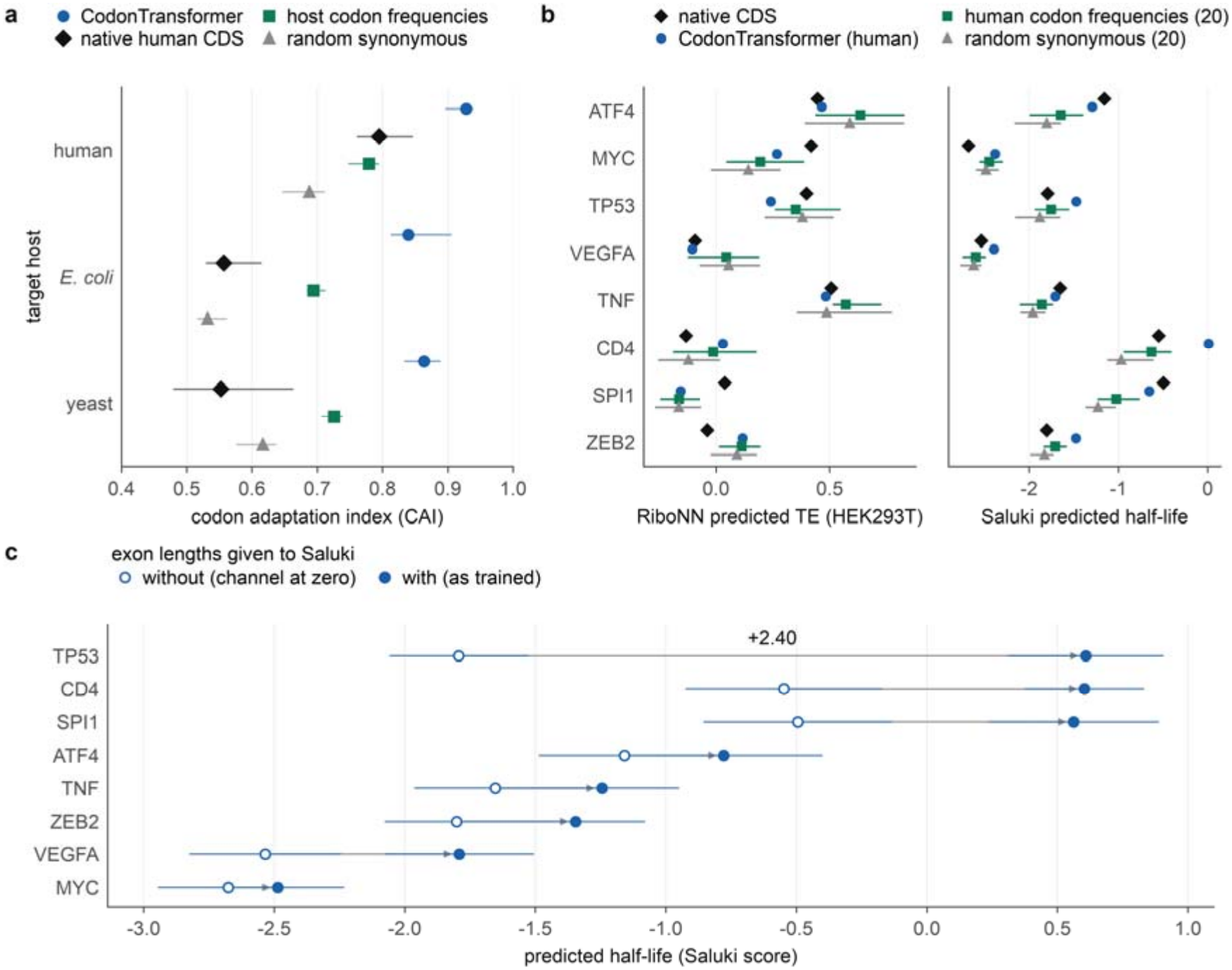
CodonTransformer recodings and Saluki’s exon-length input. **a**, Codon adaptation index (CAI), scored against each target host, of CodonTransformer recodings of eight human proteins for human, *Escherichia coli* and yeast, of the native human coding sequence (CDS) and of two random recodings (codons drawn uniformly among synonyms or by the host’s codon frequencies; 100 draws). CAI is 1 when every codon is the host’s most used synonym. Markers, medians over the eight proteins; lines, ranges. **b**, The human recodings placed back into their native transcripts and scored by RiboNN and by Saluki, without exon lengths, as recoded mRNAs are expressed unspliced. For the random recodings (20 per protein), markers are medians and lines ranges. **c**, Saluki’s predicted half-life for the eight native mRNAs without and with exon lengths (from GENCODE v49; Saluki was trained with them); points, means of the 50-member ensemble; bars, standard deviations. Saluki’s scale is a consensus half-life score, not a time.

**Supplementary Fig. 4.**
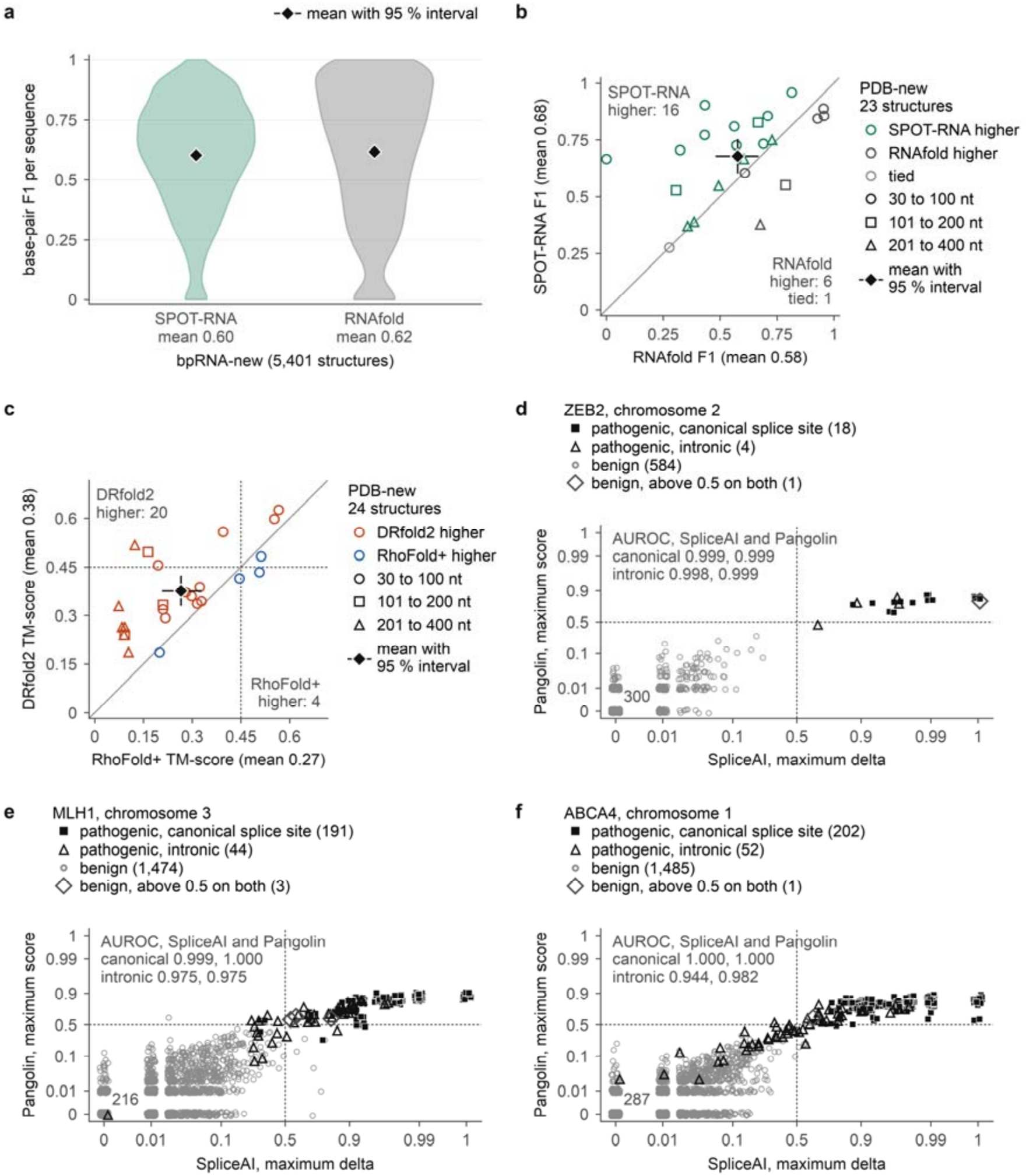
Held-out structure benchmarks and ClinVar splicing variants in three genes. **a**, Base-pair F1 per sequence for SPOT-RNA and RNAfold on bpRNA-new [48], 5,401 structures from Rfam families absent from SPOT-RNA’s training data. **b**, Base-pair F1 per structure, SPOT-RNA against RNAfold, on 23 of the 24 PDB-new targets: RNA-only chains released from 1 January 2025 to 30 September 2026, one per 80% identity cluster, none at 80% identity or more to an earlier RNA chain. Reference pairs lie within one chain, so 8K85, whose canonical pairs all join two chains, is not scored. In **a** and **b**, references hold only canonical and G-U pairs, so other predicted pairs count as errors. **c**, TM-score per target, DRfold2 against RhoFold+, on all 24 PDB-new targets (US-align, RNA mode, normalized by the reference’s modeled residues). **d** to **f**, SpliceAI maximum delta score against Pangolin maximum score for ClinVar [51] single-nucleotide variants in ZEB2 (d), on chromosome 2, which both tools trained on, and in MLH1 (e) and ABCA4 (f), on chromosomes 3 and 1, which both held out: pathogenic or likely pathogenic variants at canonical splice sites (squares) or intronic only (triangles), and benign or likely benign controls (circles; diamonds, above 0.5 on both). Each point is jittered by up to 0.15 logit units, and the controls at 0 on both are counted in that corner. The MFASS benchmark is Fig. 3d.

**Supplementary Fig. 5.**
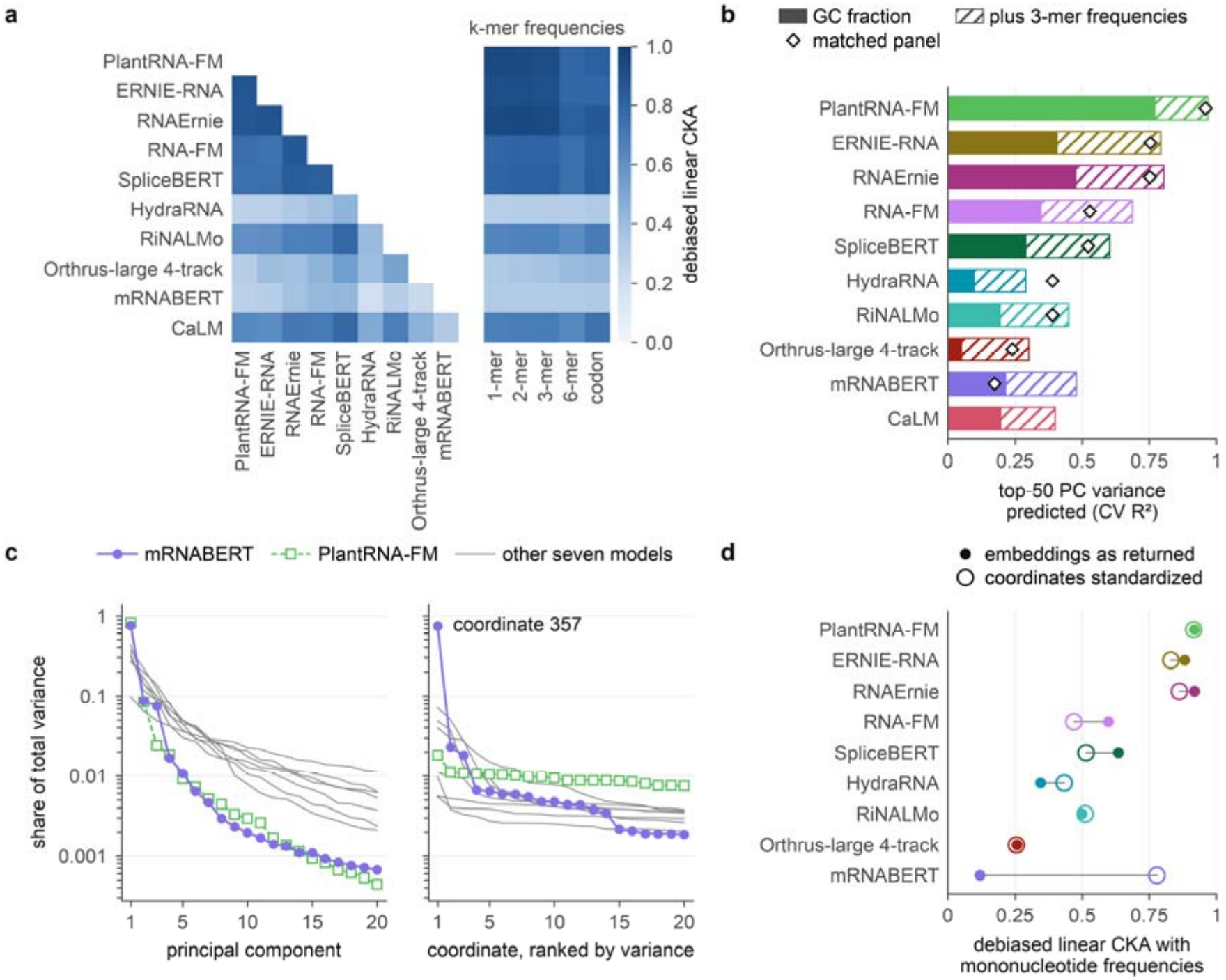
Nucleotide content and variance structure of foundation-model embeddings. **a**, Debiased linear centered kernel alignment (CKA) between the embeddings of each pair of models (left) and between each model’s embeddings and overlapping k-mer or in-frame codon frequencies of the input (right), on the coding sequence panel: 2,500 human and mouse coding sequences cut to their first 999 nucleotides. **b**, Share of the variance in each model’s top 50 principal components predicted under fivefold cross-validation from GC fraction (solid) and from GC fraction plus the 64 3-mer frequencies (solid plus hatched), on the coding sequence panel. Diamonds mark each model’s GC plus 3-mer share on the matched panel of Fig. 4c. The largest change is mRNABERT’s share, which rises from 0.17 to 0.48. **c**, Share of the total variance carried by each principal component (left) and by each embedding coordinate, ranked by variance (right), on the matched panel. mRNABERT’s first principal component carries 76.8% of its variance, and one coordinate (357, counted from zero) carries 75.45% by itself. PlantRNA-FM is shown because its first principal component carries the largest share of any model (82.2%). **d**, Debiased linear CKA between each model’s embeddings and mononucleotide frequencies on the matched panel, as in Fig. 4b, with embeddings as returned and with coordinates standardized.

**Supplementary Fig. 6.**
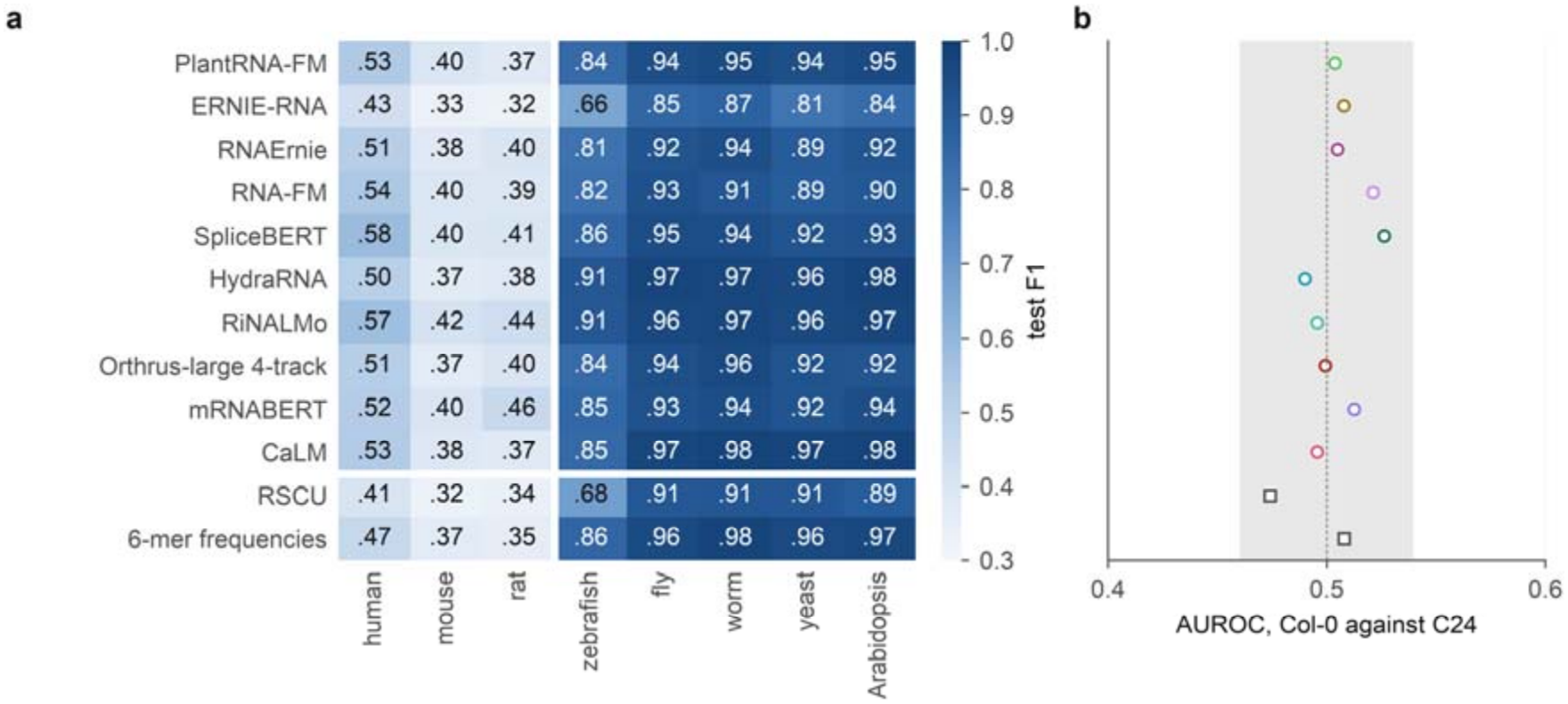
Cross-species classification. **a**, Test F1 for each species, for every embedding and baseline of Fig. 4e, computed from the test confusion matrices. **b**, Negative control: AUROC for separating the coding sequences of two *Arabidopsis thaliana* accessions, Col-0 and C24, whose genomes were annotated by different pipelines. Dashed line, chance. Gray band, where 95% of AUROCs fall with random labels on the same 412 Col-0 and 395 C24 test sequences.

**Supplementary Fig. 7.**
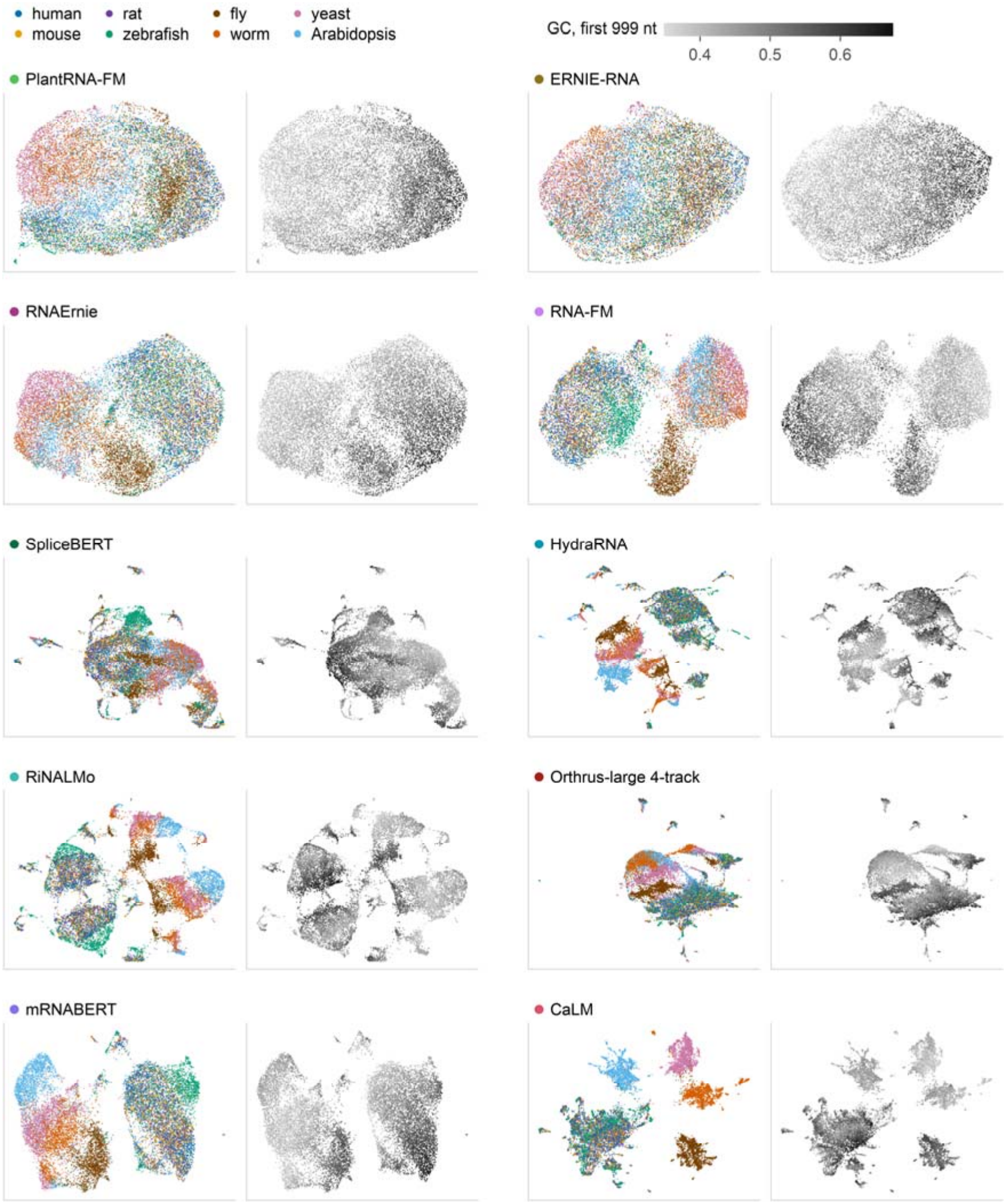
UMAP of cross-species protein-coding gene embeddings. The 2,000 coding sequences from each of human, mouse, rat, zebrafish, fly, worm, yeast and *Arabidopsis thaliana* Col-0 (first 999 nucleotides; the C24 control left out), embedded by each model and projected as in Fig. 4f: UMAP of the first 50 principal components of the standardized embeddings, cosine distance, 30 neighbors, minimum distance 0.3. Each model has one map colored by species (left) and one by GC content of the 999 nucleotides (right; one color scale, clipped at 0.35 and 0.68, for every map). Models run row by row in the order of Fig. 4, with CaLM, which reads codons, last. For display only; no number is read from a projection.

**Supplementary Fig. 8.**
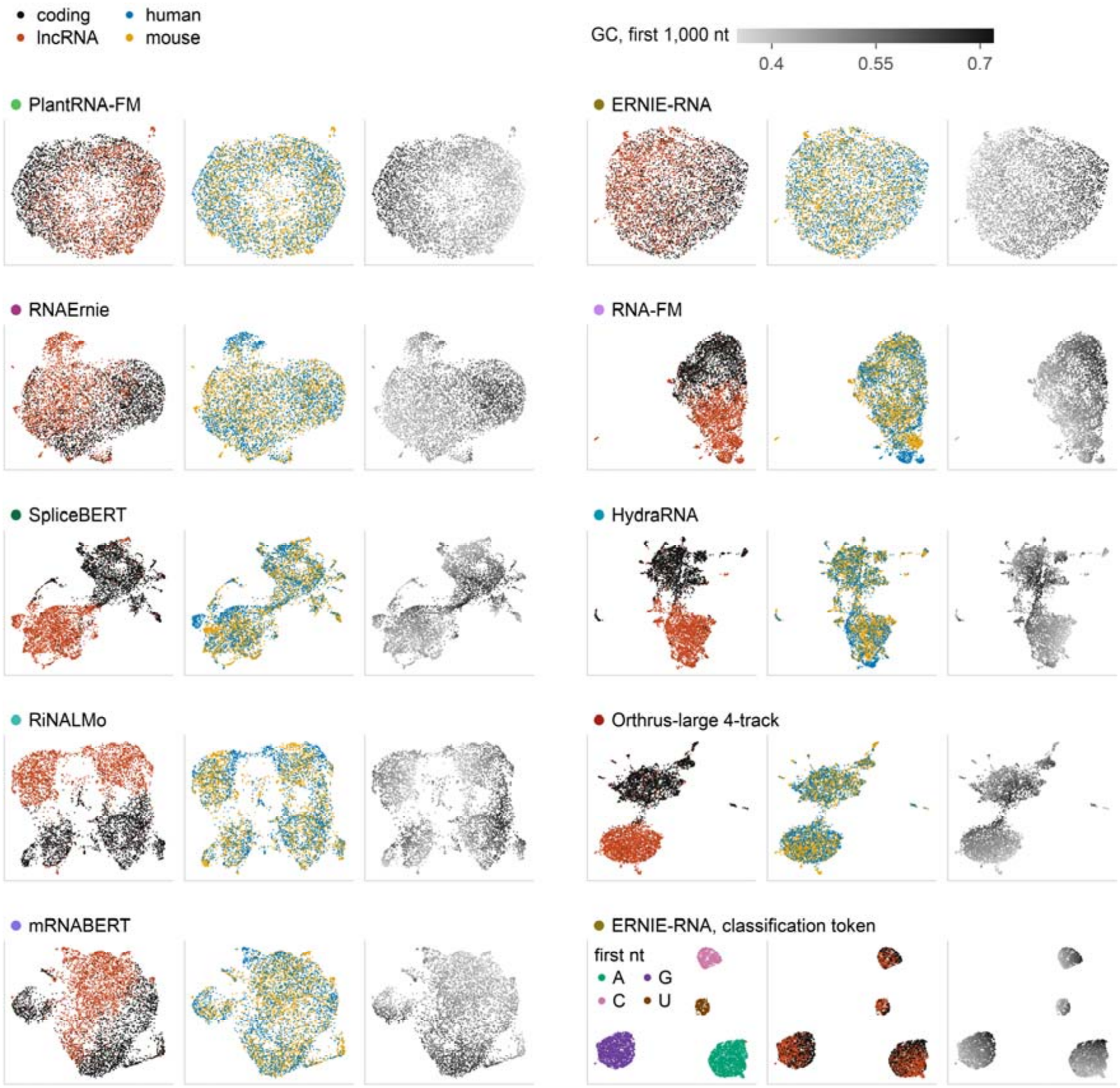
UMAP of mouse and human FM embeddings. The 5,000 transcripts of the matched panel (human and mouse coding and lncRNA transcripts, first 1,000 nucleotides), embedded by each model and projected as in Fig. 4f. UMAP of the first 50 principal components of the standardized embeddings, cosine distance, 30 neighbors, minimum distance 0.3, colored by biotype (left), species (middle) and GC content of the first 1,000 nucleotides (right; one color scale, clipped at 0.35 and 0.72, for every map). CaLM, which reads coding sequences only, is not shown. ERNIE-RNA’s maps use the mean of its token outputs, except bottom right, its classification-token vector, colored by the first nucleotide of the input (left), biotype and GC: its four islands are the four possible first nucleotides.

**Supplementary Fig. 9.**
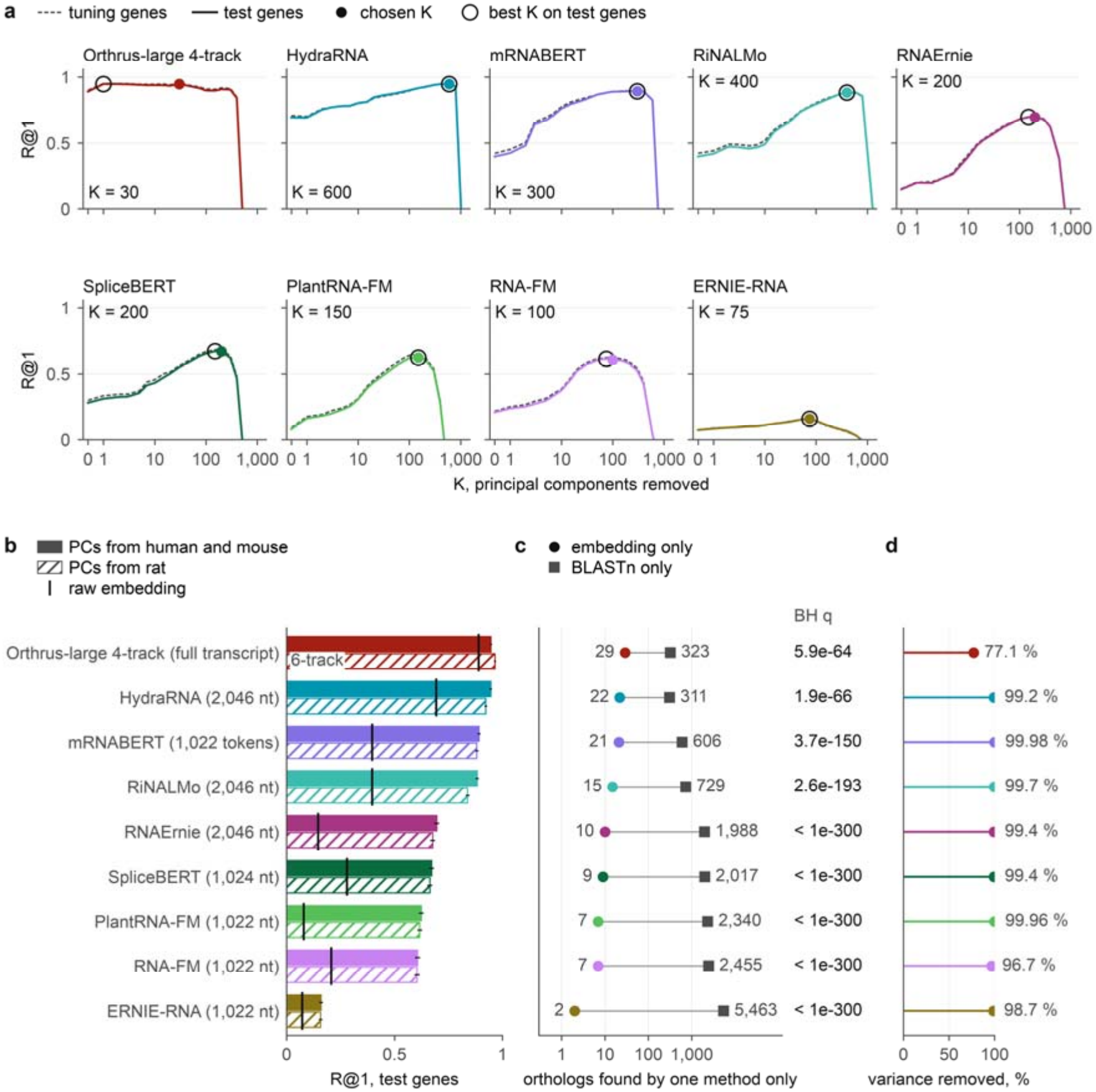
Human to mouse protein-coding ortholog retrieval. **a**, Recall at rank 1 (R@1) against K, the number of top principal components (PCs) of the joint human and mouse embedding matrix removed, on the 8,424 tuning genes (odd-numbered autosomes), where K was chosen, and on the 6,733 test genes (even-numbered autosomes). **b**, Test R@1 at the chosen K with PCs fitted on human and mouse or on rat protein-coding transcripts, with Wilson 95% intervals. Orthrus-large 4-track has no rat embedding, so its rat bar uses Orthrus-large 6-track. **c**, Test genes whose ortholog ranked first only with the embedding at the chosen K or only with BLASTn on the window that model read; exact McNemar q, Benjamini-Hochberg-adjusted across the nine models. **d**, Share of the variance of the joint matrix held by the removed PCs.

**Supplementary Fig. 10.**
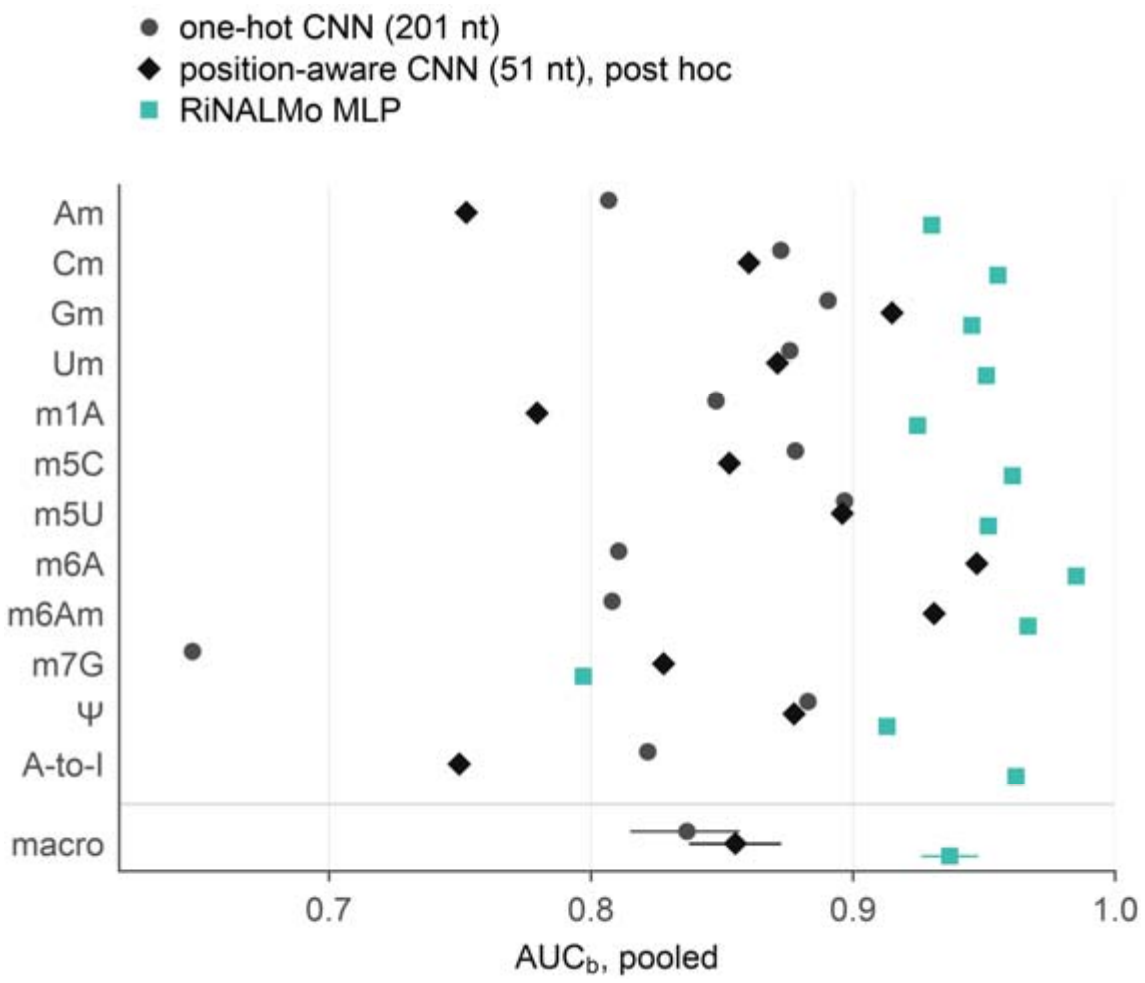
RiNALMo with an MLP head outperforms one-hot CNNs on most modifications. Pooled AUC_b_ per modification on the 1,200 test rows for the one-hot CNN (201 nucleotides, global max pooling), RiNALMo MLP and a position-aware CNN (51-nucleotide window chosen on validation). Mean of five seeds. 95% bootstrap intervals for the macro row only. Am, Cm, Gm and Um, 2’-O-methyl A, C, G and U; m1A, N1-methyladenosine; m5C, 5-methylcytidine; m5U, 5-methyluridine; m6A, N6-methyladenosine; m6Am, N6,2’-O-dimethyladenosine; m7G, 7-methylguanosine; Ψ, pseudouridine; A-to-I, adenosine-to-inosine editing.

